# Systematic collateral repression challenges gene-level interpretation of CRISPRi screens

**DOI:** 10.64898/2026.12.23.776411

**Authors:** Michael A. Schoeber, Ariadna Villanueva, Matthias Anagho-Mattanovich, Venu Thatikonda, Philipp Leippe, André F. Rendeiro, Giulio Superti-Furga

## Abstract

CRISPR interference (CRISPRi) is widely used to assign biological functions to individual genes. The reliability of such assignments depends on the transcriptional specificity of the perturbation. Across eight single-cell CRISPRi datasets from four publicly available studies, we show that dCas9-KRAB represses neighbours well beyond 1 kb. Collateral repression covaries with on-target knockdown. Across the eight datasets, mean neighbour repression relative to expression-matched distant genes ranged from 33% to 68% within 1 kb and from 6% to 12% at 10–20 kb. Repression remained detectable at 20–50 kb among protein-coding neighbours classified as independent in the pooled analysis of five cell lines. Nearly a quarter of library targets have another annotated gene within 1 kb of the guide, and such targets are called hits more often and yield more differentially expressed genes, overlapping those of the neighbour’s own perturbation. We provide a framework that estimates collateral repression from distance and knockdown and flags the perturbations most exposed to it. Across 16 hit lists from eight datasets, a mean of 46.2% of entries per list met at least one criterion for potential confounding by a neighbouring gene, warranting closer scrutiny of gene-level attribution without establishing misattribution. Our findings reveal a systematic discrepancy between the precision of genomic targeting and the specificity of transcriptional repression, with implications for the design and interpretation of CRISPRi screens and the training of predictive models of cellular responses.

## Main

A central premise of perturbational functional genomics is that the phenotype elicited by a targeted genetic perturbation can be attributed to the gene under investigation. The validity of this inference depends critically on the molecular specificity of the perturbation. Genome-scale CRISPR interference (CRISPRi) is widely used to assign biological functions to individual genes, and the atlases it produces are distributed and annotated as collections of single-gene perturbations^1,2^. The downstream analyses inherit that annotation, from hit calling to the training of models that predict cellular responses from a gene’s identity. That annotation rests on an assumption that is rarely stated: that dCas9-KRAB silences only its intended target.

A bidirectional promoter can drive transcription of two genes^3,4^. Antisense and read-through transcripts can also give rise to overlapping gene annotations^5,6^. Studies of bidirectional promoters have documented co-repression or correlated screening phenotypes for nearby targets^3,7^. In K562, Replogle et al. reported neighbouring-gene knockdown for about 7.5% of perturbations, using the immediately flanking expressed genes to define neighbours^1^. In a direct Perturb-seq comparison of nearby gene pairs, Drepanos et al. detected neighbour repression with CRISPRi and found no significant reductions with CRISPR knockout^8^. Recruitment experiments provide context for effects at greater distances. The KRAB domain recruits KAP1/TRIM28^9^. Ayyanathan et al. observed local enrichment of KAP1, HP1 and SETDB1 around a repressed reporter promoter^10^. Direct recruitment of HP1α at an engineered Oct4 locus produced an H3K9me3 domain spanning up to about 10 kb^11^.

In tethered-KRAB experiments, promoters several tens of kilobases away were repressed, with stronger effects generally within 15 kb^12^. Gene density, transcriptional activity and pre-existing repressive marks predicted susceptibility to silencing in this system^13^. In synthetic dual-gene reporters, Lensch et al. found that KRAB-mediated silencing reached a neighbouring gene 5 kb away within hours, with a delay that increased with distance. The tested cHS4 insulators did not prevent silencing. In the AAVS1 reporter system, they also detected H3K9me3 enrichment extending approximately 50–60 kb beyond the reporter^14^. At endogenous loci the picture is similar but locus-dependent. At the β-globin locus, dCas9-KRAB targeting an enhancer increased H3K9me3 at discrete sites up to 4.5 kb away and reduced chromatin accessibility at promoters up to 25 kb away^15^. In Amabile et al.’s hit-and-run epigenetic editing experiment, *B2M* was the only significantly downregulated gene in a 200-kb interval centred on *B2M*^16^. More generally, mark deposition and repression need not track one another^17,18^, so the extent of H3K9me3 spreading is an unreliable proxy for the extent of transcriptional silencing. In 2022, Lensch et al. noted that available ChIP-seq data had yet to establish the extent of H3K9me3 spreading beyond the gene body after dCas9-KRAB recruitment to an endogenous promoter^14^. Here we characterize neighbouring-gene repression at endogenous loci, quantifying its magnitude as a function of distance, and show how it affects the interpretation of screen hits. How frequently does CRISPRi repress neighbouring genes? Over what genomic distances does this occur? And to what extent does collateral repression affect the interpretation of functional genomic screens?

## Results

### Collateral repression extends tens of kilobases beyond the targeted site

We analysed eight single-cell CRISPRi datasets from four publicly available studies: the genome-scale K562 screen and the essential-scale RPE1 screen, which included additional selected genes^1^, HCT116 and HEK293T^19^, the iPSC line KOLF2.1J^20^, and an atlas of primary CD4 T cells at rest and 8 or 48 h after restimulation^21^. For each target, we pooled unique molecular identifier (UMI) counts across cells with the same gene perturbation, calculated log_2_ fold changes relative to non-targeting controls, and compared each neighbour’s LFC with the mean of expression-matched distant genes in the same perturbation. This difference is the contrast with a median of 214 distant genes contributing to each comparison (**Fig. 1a**). Distance was measured from the nearest retained guide anchor to the neighbour’s annotated gene start, as a proxy for its transcription start site (TSS), with the closest annotated transcript start evaluated as an alternative definition (**Supplementary Figs. 6b,c** and **7**). Contrasts were averaged across neighbours within each distance window and then across targets, so that every target carries equal weight.

**Fig. 1.**
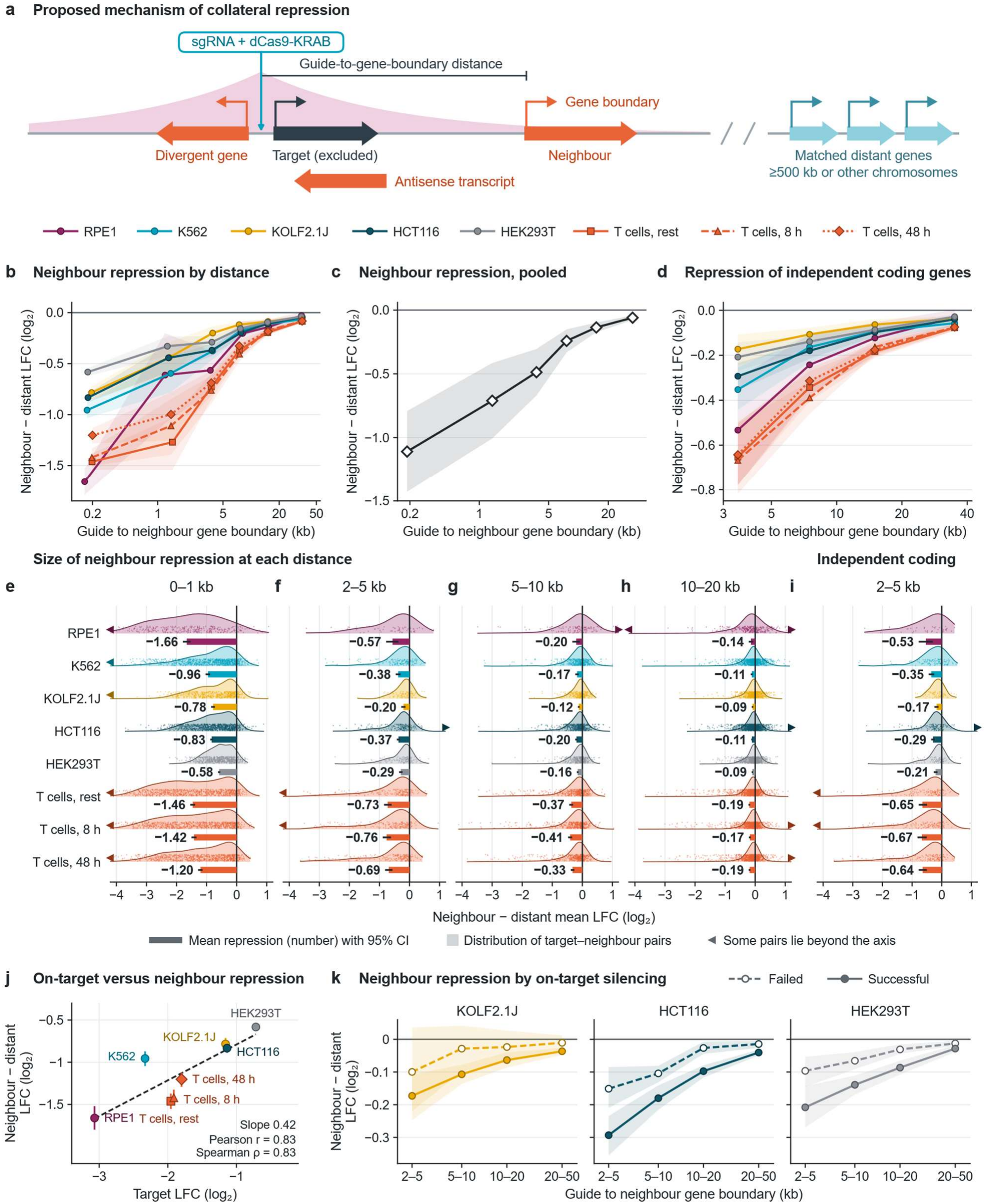
Collateral repression of neighbouring genes by guide distance. **a**, Candidate explanations for collateral repression. **b**, Mean neighbour LFC relative to expression-matched distant genes, by distance from the nearest guide anchor to the neighbour’s annotated start, for each dataset. **c**, Random-effects estimates pooled across eight datasets, with approximate 95% confidence intervals (Methods). **d**, Mean contrasts for independent protein-coding genes at 2–50 kb. Points are plotted at the median target–neighbour distance within each window (b, c) or at the window midpoint (d). **e–h**, Distributions of target–neighbour contrasts at 0–1, 2–5, 5–10 and 10–20 kb, respectively, shown as density curves with individual pairs as points; bars and numbers give target-weighted means. **i**, As in e–h, for independent protein-coding neighbours at 2–5 kb. Triangles mark values beyond the axis range. Targets in **b–i** have ≥30 cells and self (target) LFC ≤−1. **j**, Median on-target knockdown versus mean neighbour repression within 1 kb across datasets. **k**, Neighbour repression at 2–50 kb in KOLF2.1J, HCT116 and HEK293T after successful (self-LFC ≤−1, filled symbols and solid lines) or failed (self-LFC >−0.3, open symbols and dashed lines) on-target knockdown. Bands in b, d and k and intervals in e–j are 95% locus-bootstrap intervals.

Neighbour repression was strongest within 1 kb and declined with distance in all eight datasets (**Fig. 1b,c**). Within 1 kb, mean neighbour LFCs were −1.66 in RPE1, −0.96 in K562, −0.83 in HCT116, −0.78 in KOLF2.1J and −0.58 in HEK293T, and in T cells −1.46 at rest, −1.42 after 8 h and −1.20 after 48 h of stimulation (**Supplementary Table 1** and **Supplementary Fig. 1**). The effect persisted among protein-coding neighbours classified as independent by genomic annotation after excluding shared loci, including overlapping annotations and genes whose annotated starts lie less than 2 kb apart (**Supplementary Table 3**). Pooled across the five cell lines, contrasts (means) were −0.28 [−0.42, −0.14] at 2–5 kb, −0.15 [−0.20, −0.10] at 5–10 kb, −0.087 [−0.108, −0.066] at 10–20 kb and −0.039 [−0.053, −0.025] at 20–50 kb (**Fig. 1d**). Brackets indicate 95% confidence intervals throughout.

Nearly a quarter of mapped library targets (4,168/17,109, 24.4%) had another annotated gene within 1 kb of the guide binding site (**Supplementary Table 2**). Using GENCODE Comprehensive transcripts, Srikanth et al. found that approximately 17% of protein-coding genes had at least one TSS within 1 kb of another gene’s TSS^22^. Their estimate used gene-to-gene TSS distances, while ours uses guide-to-gene-start distances in the mapped library. Independent protein-coding neighbours were present for 3.4% of targets at 2–5 kb, 8.9% at 5–10 kb and 21.2% at 10–20 kb. Individual contrasts per cell line varied within each window (**Fig. 1e–i**): within 1 kb, between 44.8% and 82.3% of evaluable target–neighbour pairs had an unadjusted neighbour LFC below −0.5 across the eight datasets.

Even at 10–20 kb, 5.5 to 24.2% of perturbations with an evaluable independent protein-coding neighbour had at least one neighbour below that threshold, against an expected 1.6–15.7% of the same perturbations for distant genes matched on expression and number, an excess of 2.9 to 8.6 percentage points across the eight datasets. RPE1 had the highest frequencies in both groups (24.2% versus 15.7%).

### A trade-off between knockdown efficiency and transcriptional specificity

Across datasets, the magnitude of collateral repression within 1 kb covaried with the median strength of on-target silencing (**Fig. 1j**), and in KOLF2.1J, HEK293T and HCT116, distal repression was weaker in perturbations with failed on-target knockdown (self-LFC > −0.3) (**Fig. 1k**). Seven of the eight datasets used the same ZIM3-derived KRAB domain (Methods), including the datasets with the strongest (RPE1, −1.66) and weakest (HEK293T, −0.58) within-1 kb contrasts. The same relationship held target by target within each dataset. Pooled Pearson correlations across the five cell lines were 0.31 [0.24, 0.38] for shared-locus neighbours within 1 kb and between 0.06 and 0.15 for independent protein-coding neighbours from 2 to 50 kb, without a clear trend across windows (**Supplementary Figs. 3–5**). Within the KRAB-based systems sampled here, stronger on-target repression was associated with greater collateral repression of neighbouring genes.

### Proximity to expressed genes is associated with increased hit rates and broader transcriptional responses

Having established the genomic extent of collateral repression, we next asked whether neighbour proximity was associated with altered screen readouts where repression is strongest, within the first kilobase. In the five cell-line screens, perturbations with an expressed non-target neighbour within 1 kb had higher unadjusted Mixscape^23^ hit fractions than those without one (**Fig. 2a** and **Supplementary Fig. 2a**), and the association persisted in four of them after adjustment for cell count, baseline expression, on-target knockdown and batch, with adjusted odds ratios between 1.40 and 1.55 (**Fig. 2b**). We found no clear Mixscape association in the three T-cell conditions, where 77–89% of perturbations were called hits and the ceiling may have left little room to detect a further increase. A complementary energy test^1^ did detect enrichment of hits among targets with nearby expressed genes, including in T cells (**Fig. 2c,d**).

**Fig. 2.**
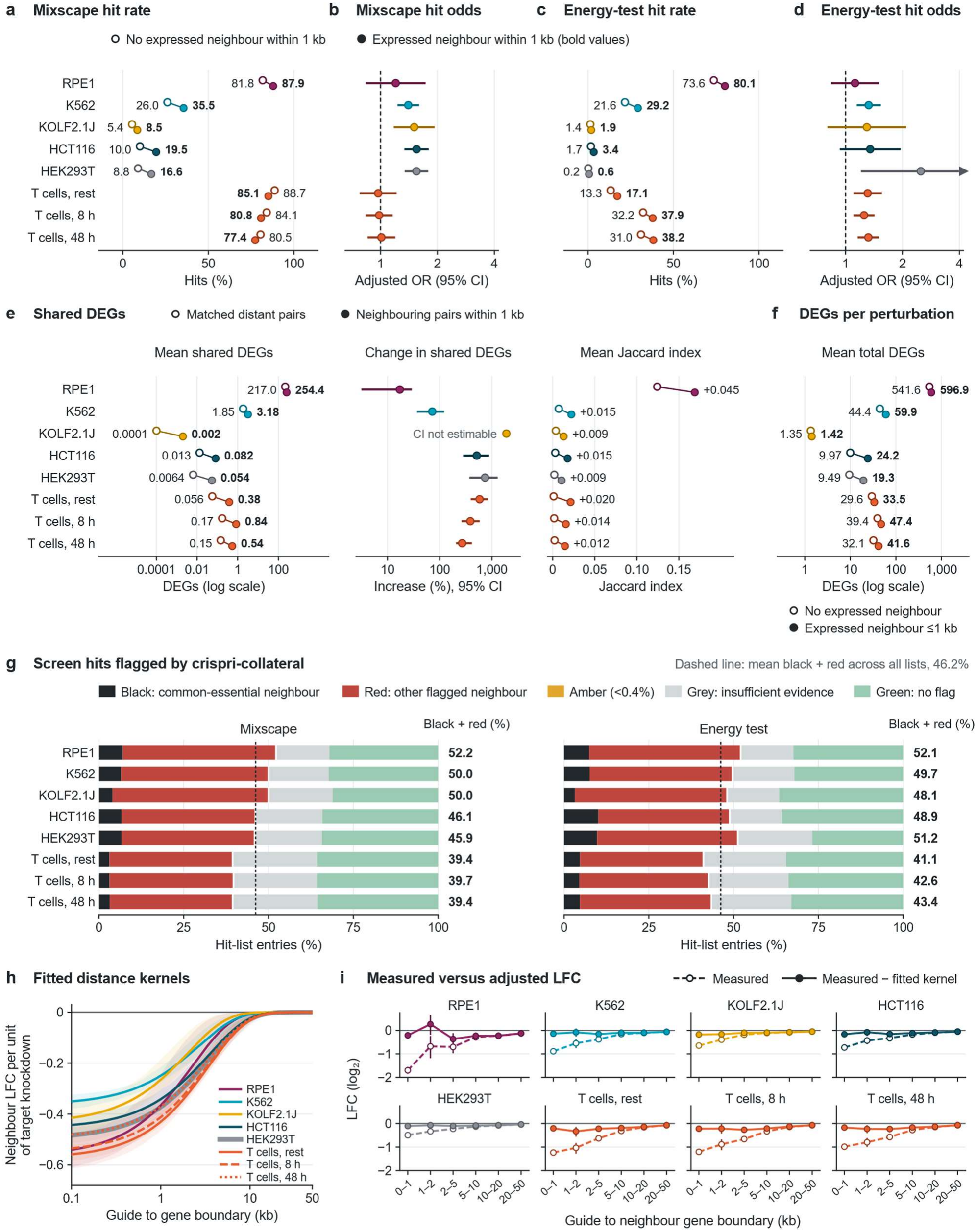
Screen readouts by neighbour proximity and model estimates of collateral repression. **a**, Percentage of perturbations called hits by Mixscape, for targets with (filled) and without (open) an expressed neighbour within 1 kb. A hit requires at least 20 classified perturbed cells. **b**, Odds of a Mixscape hit for targets with versus without a neighbour within 1 kb, adjusted for cell number, baseline expression, on-target knockdown and batch. **c**, Percentage of perturbations with a significant energy test (BH q ≤ 0.05 within each dataset), for targets with (filled) and without (open) a neighbour within 1 kb. **d**, Adjusted odds of an energy-test hit, as in b. **e**, Differentially expressed genes (DEGs) shared by perturbations of neighbouring genes within 1 kb (filled) and by matched distant perturbations (open). Left, mean number of shared DEGs with 200 matched distant controls (log_10_(count + 1)). Middle, percent change in mean overlap. Right, mean Jaccard index with up to 30 matched controls, labelled with the difference. The KOLF2.1J interval for the percent change is not estimable. **f**, Mean number of DEGs per tested perturbation for targets with (filled) and without (open) an expressed neighbour within 1 kb, including perturbations without DEGs (log_10_(count + 1)). **g**, Percentage of entries in each Mixscape and energy-test hit list by flag category from the crispri-collateral package. Labels give the combined percentage of black and red flags (**Supplementary Table 4). h**, Fitted distance kernels showing the predicted neighbour knockdown per unit of on-target knockdown as a function of distance from the guide. **i**, Measured neighbour knockdown per distance window before (open, dashed) and after (filled, solid) subtracting the fitted kernel. Each chromosome is predicted from a model fitted without it. Error bars and bands are 95% intervals (locus-clustered in b and d, locus bootstrap in e, **h** and i).

Perturbations of neighbouring genes within 1 kb shared more differentially expressed genes (DEGs) than matched distant pairs did (excess Jaccard index, 0.009–0.045; **Fig. 2e**), and targets with an expressed neighbour within 1 kb produced more DEGs on average than targets without one in all eight datasets, with 2.4-fold and 2.0-fold higher mean counts in HCT116 and HEK293T (**Fig. 2f** and **Supplementary Fig. 2c**).

Applying our package crispri-collateral to the 16 energy-test and Mixscape hit lists flagged an average of 46.2% of entries per list as potentially confounded or affected by repression of neighbouring genes (range 39.4–52.2%, **Fig. 2g** and **Supplementary Table 4**). These estimates identify perturbations for which gene-level attribution warrants particular scrutiny and do not imply that the corresponding phenotypes have been incorrectly assigned. A hit was flagged if another annotated TSS lay within 1 kb of the target TSS or if a neighbour met the atlas criteria for repression; black flags marked hits with a qualifying neighbour on the DepMap list of inferred common-essential genes^24^ (mean 5.8% per list) and red flags the remainder (40.5%); amber, green and grey categories are defined in Supplementary Table 4.

### Estimating collateral repression from genomic distance and knockdown efficiency

We modelled collateral repression from guide distance and on-target knockdown (Methods and Fig. 2h). Fitted decay *λ* scales for the primary all-neighbour model ranged from 2.0 to 3.5 kb across datasets, whereas fits restricted to independent protein-coding neighbours mostly gave longer scales, and a tenfold increase in the assumed count variance moved the scale to 27–60 kb in RPE1, K562 and HEK293T. The fitted scale therefore depends on the model assumptions and should not be read as a universal spreading distance. For each prediction the kernel was fitted without the pair’s chromosome and corrected for measurement error in on-target knockdown (Methods). Subtracting it reduced average neighbouring-gene repression on held-out chromosomes (Fig. 2i), although residuals still varied with distance.

## Discussion

Our results demonstrate a discrepancy between the specificity of genomic targeting and the specificity of the resulting perturbation. A guide may recognise its intended sequence with high specificity while the transcriptional consequences of KRAB recruitment may extend well beyond the targeted gene, including independently annotated protein-coding genes tens of kilobases away. Co-repression of genes sharing regulatory regions has been recognised for some time; what this analysis adds is its prevalence and its genomic extent across eight datasets and six cellular systems. Single-gene targeting does not guarantee single-gene perturbation.

The dependence of collateral repression on distance and on-target knockdown follows a pattern consistent with the spreading of repressive chromatin after KRAB recruitment^12,14^, although other mechanisms of local transcriptional coupling may contribute, and the extent of silencing can depend on context: in Amabile et al.’s hit-and-run epigenetic editing experiment, *B2M* was the only significantly downregulated gene in a 200-kb interval centred on *B2M*^16^.

Replogle et al. found no enrichment of neighbour knockdown among K562 perturbations with a transcriptional phenotype and negligible effects on growth^1^. The difference from our result is informative rather than contradictory. Replogle et al. asked whether neighbour knockdown was enriched in this group, whereas we compared hit rates between targets with and without an expressed neighbour, irrespective of growth phenotype. Local co-regulation could contribute to the higher hit rates and DEG counts because neighbouring genes can covary. Distal repression was weaker when on-target knockdown failed in the three cell lines with enough failures to compare (Fig. 1k). This dependence on knockdown suggests that co-regulation alone may be insufficient to explain the pattern.

In the KRAB-based systems studied here, stronger knockdown may come at the cost of gene-level specificity. This trade-off limits a conventional specificity control, because agreement between independent guides against the same promoter offers little reassurance if the guides act on the same neighbourhood. Phenotypes attributed to individual genes may in some cases reflect a neighbour, or the combined repression of several genes, which bears on the identification of essential genes, drug targets, genetic interactions and functional relationships between genes. Of particular concern is the assignment of function to poorly characterised genes, where the phenotype may originate in part from perturbation of a neighbour and there is little independent evidence to weigh against it.

Predictive models of cellular behaviour can use intended target identity as a perturbation input. If a perturbation also represses neighbouring genes, its target label can conceal part of the intervention. This could affect what models learn about gene function and how they predict cellular responses.

The systematic nature of collateral repression also offers a route to mitigating it. We provide a framework that estimates distance-dependent repression and flags potentially confounded hits in existing screens, and flagging proximal targets at the design stage makes the ambiguity explicit before a phenotype is assigned to a single gene. Two limits bound what this achieves. First, adjusting a neighbour’s measured transcript level does not undo the downstream consequences of having repressed it, so these estimates are better used to flag perturbations for follow-up than to recover an isolated gene effect. Second, the model remains incompletely calibrated, with residual distance structure at the longest ranges. Incorporating cell-type-specific transcription start sites, local chromatin features and regulatory architecture may improve it. Where unambiguous attribution matters, complementary experimental modalities such as CRISPR knockout or prime editing, selective rescue, or perturbation of the neighbour itself may be required. CRISPR knockout carries a proximity bias of its own, on a different scale: Lazar et al. used three CRISPRi datasets as non-cutting controls and found no evidence of telomeric enrichment among CRISPRi targets with inferred copy-number loss. This comparison supports a role for chromosome-arm truncations in the proximity bias observed in CRISPR–Cas9 knockout screens^25^.

The ability to target a single genomic sequence should not be equated with the ability to perturb a single gene. Accounting for the genomic context of CRISPRi perturbations will be essential for translating the growing wealth of perturbational data into reliable maps of gene function.

## Methods

### Datasets and preprocessing

Five cell-line screens and three T-cell conditions provide eight datasets across six biological systems: K562 and RPE1^1^, HCT116 and HEK293T^19^, KOLF2.1J^20^, and primary CD4 T cells at rest and 8 or 48 h after restimulation^21^.

All eight datasets used a dCas9-KRAB effector, and seven of the eight used the ZIM3-derived KRAB domain: RPE1 (ZIM3 KRAB-dCas9-P2A-BFP), HCT116 and HEK293T (dCas9-mScarlet-ZIM3), KOLF2.1J (ZIM3 KRAB-dCas9) and the three CD4 T-cell conditions (ZIM3 KRAB-dCas9-BlastR). K562 used the earlier KOX1-derived dCas9-BFP-KRAB. We used the deposited UMI count matrices and the original authors’ perturbation assignments. Cells carrying different guides against the same target were pooled. Gene coordinates and biotypes came from the gene-only Cell Ranger GRCh38 1.2.0 annotation file (cellranger-GRCh38-1.2.0_only_genes.gtf), and gene names that did not map to a single gene were excluded.

### Guide positions

To place each guide on the genome, we searched for exact matches on both strands of the target’s chromosome (GRCh38) within 100 kb of the annotated target gene start. Guides from the original libraries and the T-cell library were matched with a 19-base core (the 20-base guide without its first base); the T-cell cores were checked against the deposited 19-base sequences. KOLF2.1J guides were matched with all 20 bases. If a guide matched more than once, we kept the match closest to the target gene start. Guides that matched only outside this window were excluded. Each guide’s position (anchor) was set 9 bp from the leftmost coordinate of the inferred 20-base guide. We did not search the rest of the genome for off-target matches. Only guides present in each dataset were used. Distances were measured from the nearest retained guide, whereas expression included all cells assigned to the target.

### Pseudobulk expression and the local-versus-far contrast

For each target, raw UMI counts were summed over all of its cells, separately for each control stratum (the batch, sample or donor grouping used in that dataset, defined below). Counts per million (CPM) were computed from the total counts over all measured features. The cell-level analyses (Mixscape and the energy test) instead normalized each cell to 10,000 counts. The control reference was the CPM of non-targeting control cells, weighted by how the target’s cells were distributed across strata, without downsampling. Strata were batch (KOLF2.1J), sample (HCT116, HEK293T) or donor/lane (T cells, matched before pooling); RPE1 and K562 controls were pooled. For target t, gene g and stratum s, n_*ts*_ is the number of target cells and R_sg_ the control CPM:

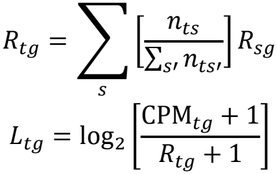

To remove expression changes that are not specific to the guide’s neighbourhood, we subtracted the mean LFC of expression-matched distant genes from each neighbour’s LFC. ℱ_t,bin(g)_ is the set of distant genes in the same baseline-expression bin as gene g, and *N*_tw_ is the set of eligible neighbours in window w:

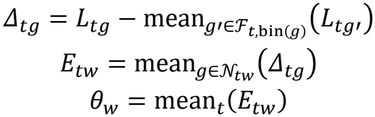

Distance was measured from the nearest retained guide anchor to the neighbour’s annotated gene start (interval start for genes on the positive strand, interval end for genes on the negative strand), which we used as a proxy for the transcription start site (closest-transcript TSS as an alternative definition in Supplementary Figs. 6b,c and 7). Distance windows were 0–1, 1–2, 2–5, 5–10, 10–20 and 20–50 kb, each including its lower and excluding its upper bound. The target gene itself was never counted as a neighbour. A gene counted as expressed if its control mean was at least 0.05 UMI per cell and it was detected in at least 10% of control cells. Distant genes were on another chromosome or at least 500 kb from every retained guide on the same chromosome, with no maximum distance (alternative references in Supplementary Fig. 6a). Expressed genes were ranked by control mean and split into 40 bins; a target–neighbour pair was excluded if the neighbour’s bin contained fewer than three distant genes (no pair met this condition; the pool size was near-constant within each dataset, from 189 genes in KOLF2.1J to 277 in HEK293T). Primary analyses used targets with at least 30 cells and self-LFC ≤−1. Deep-knockdown and failed-knockdown cohorts used self-LFC ≤−2 and >−0.3, respectively. Neighbours were first averaged within each target and window, and targets were then weighted equally. The median self-LFC per dataset used all evaluable targets with an expressed neighbour within 50 kb, regardless of knockdown strength. For the threshold comparison at 10–20 kb, we used the same eligible targets for both groups. For each target we recorded whether at least one evaluable independent protein-coding neighbour had an unadjusted LFC below −0.5 and compared this with the background rate expected for distant genes, calculated exactly as the probability that at least one gene below −0.5 is drawn when as many distant genes as the target had neighbours are sampled without replacement from the same expression bins; no distant set was drawn, and this background can include genuine responses. We report the fraction of targets meeting each criterion within each dataset. The separate summary within 1 kb uses target–neighbour pairs as its denominator.

### Neighbour classes

A neighbour was assigned to the shared-locus class if it met one of four rules, checked in order (Supplementary Table 3): (1) antisense biotype, an -AS name suffix with optional digits, or overlap with the target on the opposite strand; (2) a read-through-like name, in which one gene symbol is a token of the other after splitting at hyphens, underscores or periods; (3) any other overlap of the annotated gene intervals; (4) annotated gene starts less than 2 kb apart. All other neighbours were classified as independent coding or independent non-coding by biotype. The class describes how a neighbour relates to the target, whereas the window describes its distance from the guide. All four rules were applied in every window, and the name rules have no distance limit. Distant reference genes were matched on expression only and were not filtered by regulatory domain.

### Neighbouring genes around library targets

To count how many library targets have neighbours, we used all annotated genes, without an expression filter, and the 17,109 targets in the mapped guide library with a retained guide that had exactly one match in the search window on the target chromosome. For each class and window, we counted the targets with at least one neighbour. Percentages were computed separately for each class and window and therefore do not add up. The separate T-cell guide library was not included.

### Self-knockdown and neighbour effect

Within each dataset, class and window, we correlated each target’s on-target knockdown (self-LFC) with the mean knockdown of its neighbours. All eligible targets were included, regardless of knockdown strength. We report Pearson r with 95% percentile intervals from 2,000 locus-bootstrap draws, computed only if at least 90% of draws succeeded, and Spearman ρ. For pooling, r was transformed to *ζ* = atanh(*r*), pooled with its bootstrap variance across the five cell-line screens using the random-effects estimator below, and transformed back with tanh. T-cell conditions were not pooled. Correlation intervals were not adjusted for multiple testing. For Fig. 1j, we fitted an unweighted least-squares line through the eight dataset means.

### Figure displays

Lines in distance profiles connect the window means; open markers show windows for which no interval could be estimated. Axis limits affect only the display, and all statistics use unclipped values. Quantile curves in Supplementary Figure 2 show the 0.5th–99.5th percentiles, whereas means and count ratios use all eligible targets.

### Statistics

Because nearby targets are not independent, targets were grouped into loci. Targets were sorted by chromosome and leftmost retained guide anchor, and consecutive targets whose anchors were at most 1 Mb apart were placed in the same locus, so a locus can span more than 1 Mb. Summaries of neighbour knockdown, correlations and DEG overlap used 2,000 bootstrap draws in which whole loci were resampled. Logistic models used locus-cluster-robust t intervals^26^, and model parameters used 200 locus-bootstrap refits (see “Collateral model”). Intervals are 2.5th–97.5th percentiles and required at least two loci. Two-sided bootstrap p values were computed from the centred bootstrap distribution:

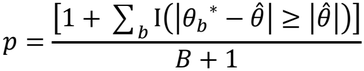

To pool K dataset estimates θ_ј_ with bootstrap variances v_ј_, we define 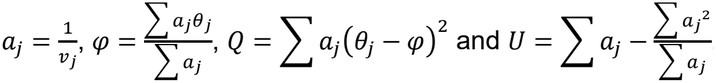

DerSimonian–Laird variance^27^ and modified Hartung–Knapp pooling^28,29^ are:

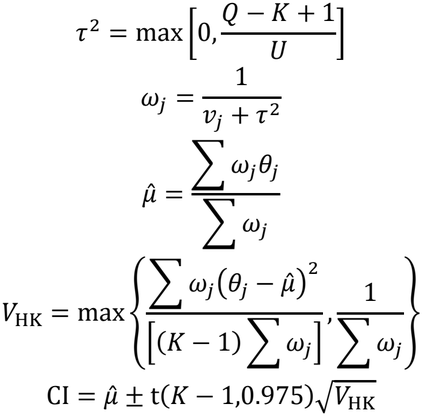

Estimated 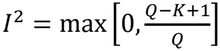for Q>0, and zero otherwise^30^. The eight-dataset pool in Figure 1c treats the three T-cell conditions as independent although they share donors, so its intervals are approximate. The pools in the Supplementary Figures include only the five cell-line screens. For each Mixscape hit definition, the energy-test hit association and each overlap metric, p values were adjusted with the Benjamini–Hochberg procedure^31^ across 144 tests (eight datasets × six windows × three classes). Energy-test q-values for individual targets were adjusted separately within each dataset. Tests that could not be estimated were kept in the number of tests.

### Mixscape and hit calling

For the four original cell-line datasets, cells were classified with Mixscape^23^ (Pertpy 1.1.1^32^) after normalization to 10,000 counts, with a log fold-change threshold of 0.1, a p-value cutoff of 0.05 and otherwise default settings. For KOLF2.1J (Pertpy 0.10.0), we used 60 PCA components and signature dimensions, 30 nearest control neighbours, scaled data, Wilcoxon tests, 10 iterations, a minimum of two DE genes and knockout classification. All genes were used, without restriction to highly variable genes, and other options were left at their defaults. T-cell settings are described under “T-cell processing”. For target t, M_t_ is the number of cells analysed by Mixscape, m_t_ the number classified as perturbed, and 100m_t_/M_t_ is the percentage of Mixscape-positive cells (Supplementary Fig. 2a). A target was called a hit if at least 20 of its cells were classified as perturbed, *H_t_* = I(*m_t_* ≥ 20); *H_t_* = I(*m_t_* > 0) was used as a sensitivity analysis. X_tw_ is 1 if the target has at least one eligible expressed neighbour in the given window and class, and 0 otherwise. The primary model uses neighbours of all classes within 1 kb. Models included all targets with at least 30 cells and complete covariates, regardless of knockdown strength. The adjusted model is:

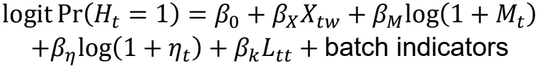

Here η_t_ is the mean UMI count of the target gene per control cell. Covariates that were constant within a dataset were dropped. The model was fitted as a binomial GLM by maximum likelihood. For design vector z_t_, fitted probability π_t_, N targets, D fitted coefficients and G loci, with ℐ the Fisher information, u_ℓ_ the score sum of locus ℓ and f a small-sample correction, the cluster-robust covariance is:

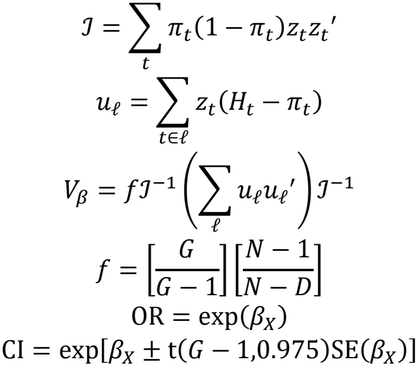

Models were not estimated if they had too few observations or loci, complete separation or rank deficiency, or if they did not converge. Two-sided p values use the same t distribution. The primary model (all neighbours within 1 kb) included 1,654 (RPE1), 6,974 (K562), 11,007 (KOLF2.1J), 16,241 (HCT116), 16,601 (HEK293T), 10,489 (resting T cells), 10,569 (8 h) and 10,544 (48 h) targets.

### Energy test and hit calling

To test whether a perturbation changed the transcriptional state of cells, we compared perturbed cells with technically matched non-targeting control cells using the energy statistic^33^ defined by Replogle *et al*. (STAR Methods, p. e9)^1^, with ordinary Euclidean distances. For perturbed cells P_1_,…,P_n_ and control cells C_1_,…,C_m_ in PCA space, we calculated:

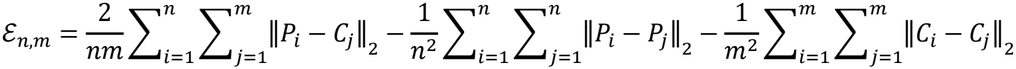

Distances are Euclidean, not squared, and the within-group sums include the zero self-distances. Preprocessing, control matching and permutations were set up for this study as follows.

Cells were randomly sampled from the raw UMI matrices, normalized to 10,000 counts and log1p transformed. A separate training set was drawn first: up to 20 cells per target, leaving at least 30 for testing, and up to 400 non-targeting controls. Genes detected in at least three training cells were kept, and up to 2,000 highly variable genes were selected using Scanpy’s implementation of the Seurat method^34^. Features were scaled with the training means and sample standard deviations, clipped to [−10, 10] and reduced to up to 50 principal components by randomized PCA^35^ on the training cells. Training cells were not used for testing.

For testing, we used up to 100 cells per target and initially up to 1,000 controls per technical stratum. Each comparison used equal numbers of target and control cells in each stratum, plus a separate control set of the same size that served as a pseudo-target. All cells were sampled without replacement, and at least 30 matched target cells were required. Strata were gem group (RPE1, K562), batch/channel (KOLF2.1J), sample (HCT116, HEK293T) and donor/lane (T cells). The same controls could be used for different perturbations.

Labels were permuted 10,000 times within strata, keeping group sizes fixed, and p = (1 + number of permuted statistics ≥ observed)/10,001^36^. A target was called a hit at Benjamini–Hochberg q ≤0.05 within its dataset. Pseudo-target tests, used to check calibration, were corrected separately.

Hit fractions used all testable targets with or without an eligible expressed neighbour, regardless of knockdown strength. Adjusted logistic models were fitted as described for Mixscape, with the number of matched tested cells replacing the Mixscape cell count, and p values were adjusted across the 144 tests (Statistics).

### Differential-expression counts and overlap

A gene was called differentially expressed (DEG) at adjusted p≤0.05 and |log_2_FC|≥0.25. For the five cell-line screens we used cell-level Wilcoxon tests; for T cells we used the published donor-replicated DESeq2^37^ results and their eligibility rules^21^. The total DEG count of a target was the number of genes significantly up- or downregulated in its available results. Tested targets without DEGs counted as zero, untested targets were excluded, and the targeted gene itself was not removed. Count ratios between targets with and without a close neighbour are ratios of arithmetic means within each dataset, without covariate adjustment. For overlap, we compared each focal target t with its neighbouring target t′ and with matched distant targets t″, using only genes tested in all of them and excluding t, t′ and t″ themselves. With DEG_t_ the set of DEGs of target t, Jaccard overlap is:

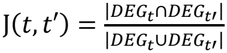

Fig. 2e (right) shows this unsigned overlap. Distant targets are on another chromosome or at least 500 kb from all guide anchors of the focal target. For Jaccard overlap, they were matched to the neighbour within its batch on log(1+cell count), log(1+baseline expression), self-LFC and log(1+number of up- and downregulated DEGs), with each covariate scaled by its pooled standard deviation. From the 128 nearest candidates within a Euclidean distance of 1.5, up to 30 were sampled without replacement. Excess overlap is J(t,t′)−mean_t″_ J(t,t″), averaged first over matched controls, then over neighbours within each target and window, and finally over targets with equal weight. Intervals and centred p values use 2,000 locus-bootstrap draws. Pairs without a matched distant control were excluded (all six windows combined): 2 (RPE1), 10 (K562), 80 (KOLF2.1J), 19 (HCT116), 36 (HEK293T), 16 (resting T cells), 4 (8 h) and 2 (48 h). For shared-DEG counts (Fig. 2e, left and middle), each near pair was compared with 200 distant targets from the neighbour’s batch, sampled without replacement from all candidates within a standardized Euclidean distance of 1.5 on log(1+cell count), log(1+baseline expression), self-LFC, log(1+number of upregulated DEGs) and log(1+number of downregulated DEGs). Pairs with fewer than 200 eligible controls were excluded without relaxing the caliper (KOLF2.1J retained 497 of 769 pairs). Percent change is 100 × (near − distant)/distant, with 2,000 locus-bootstrap draws; no interval is reported if any draw has a zero distant mean.

### T-cell processing

Cells flagged as low quality by the original authors were excluded, as were cells without exactly one guide ID from the curated library. Counts were pooled across the four donors within each condition, without filtering guides by effectiveness. Targets required at least 30 cells after pooling and used the same expression thresholds as the cell-line screens. For Mixscape, perturbation signatures were computed separately per donor/lane. Each donor/lane needed at least 30 control cells; up to 100 per stratum were reserved, and controls were then added up to 2,500 per donor. Mixscape required two DE genes. Mixscape used an isolated copy of the Pertpy 0.10.0 implementation. Which targets are eligible differs between the published DESeq2 results and our pseudobulk, Mixscape and energy analyses.

### Collateral model

For each dataset, we fitted a model that predicts collateral repression from distance and on-target knockdown. Kernels fitted on all data are shown in Figure 2h, and predictions for held-out chromosomes in Figure 2i. The model used all target–neighbour pairs within 50 kb with at least 30 target cells and unambiguous gene mapping, without filtering on on-target knockdown or neighbour repression. For each neighbour gene g, its expected LFC without a nearby guide (the reference) was estimated from perturbations on other chromosomes, separately for each tercile of target cell count; both g’s chromosome and the held-out test chromosome were excluded. Reference strata required at least 20 observations from at least 10 loci. μ_g_ is the reference mean and σ_g_ its standard deviation, floored at 0.001 log_2_ units. With U_ℓ_ the sum and n_ℓ_ the number of observations in reference locus ℓ, and n observations and G loci in total, the variance of the reference mean is:

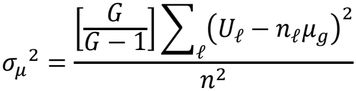

For pair i, Y_i_ is the measured neighbour LFC, κ_i_ the on-target knockdown (−self-LFC) and d_i_ the distance from the guide. The kernel and the variables used for fitting are:

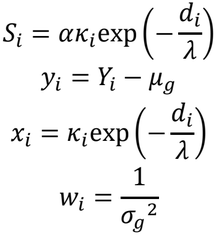

Because κ is itself measured with counting error, we used a corrected-score fit. For each of 40 log-spaced λ values from 300 to 60,000 bp, 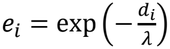, and let 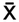 and 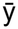 be weighted means. The fit uses:

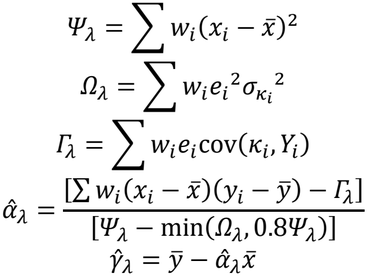

We selected λ minimizing 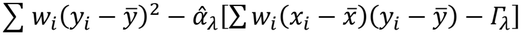. Fits required at least 20 pairs and some spread in the weighted predictor. The count-error correction was capped so that reliability stayed at least 0.2, and α was not constrained. The count error was estimated as follows.

The counting error of the pseudobulk LFC was estimated from the target’s pseudobulk library size T, treating the control reference as fixed. For a gene with count c, the multinomial delta approximation gives:

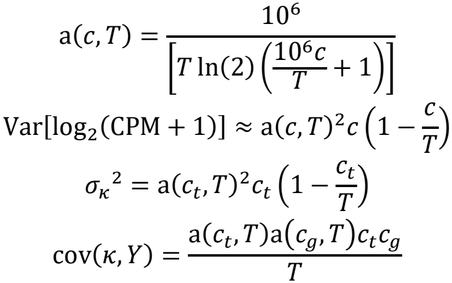

The covariance is positive because κ is the negative self-LFC. For uncertainty, α, the intercept γ and λ were refitted together in 200 locus-bootstrap draws within chromosomes, keeping reference means and dispersions fixed and excluding the held-out test chromosome. The covariance term can be negative. For a held-out pair, the residual and its predictive variance are:

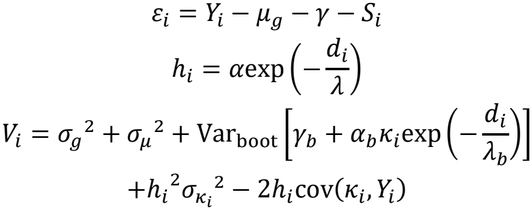

The bootstrap term captures the uncertainty of kernel and intercept together. The adjusted neighbour LFC shown in Figure 2i is *Y_i_* − *S_i_*. For residuals before adjustment (Supplementary Fig. 2d), a separately fitted intercept-only baseline was subtracted; after adjustment, the intercept was refitted. Held-out gain is the reduction in squared error relative to an intercept-only baseline, divided by each gene’s reference variance and averaged over targets. Calibration was measured as the fraction of pairs per target with 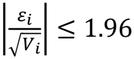. For a calibrated model this fraction is 95%; fractions were averaged equally across targets. Intervals for the held-out distance profiles use 200 locus resamples of target means, with predictions fixed. Sensitivity analyses (i) used only independent coding neighbours and excluded gene-name-family matches, (ii) omitted the count-error correction or (iii) multiplied the count variance and covariance tenfold. Two gene symbols form a name family if they are identical after removing trailing digits and at least three characters remain.

### Use of AI tools

During the preparation of this work, the authors used ChatGPT 6.1 Sol, GPT-5.4, Astra 6.2 and Claude Opus 5 and Opus 5.5 to assist with code development, checking of analyses and reported values, and editing of the manuscript text. The authors reviewed and edited all output and take full responsibility for the content of this article.

## Data availability

All eight datasets are previously published and publicly available. Mapped guide coordinates and source data will be released at peer reviewed journal publication.

## Code availability

When this preprint is posted, the hit-flagging package crispri-collateral will be made publicly available at https://github.com/MichaelS27A/crispri-collateral (version 0.1.0) under the MIT licence. The analysis code for this study will be released at peer reviewed journal publication.

## Supplementary Information

### Supplementary Tables

**Supplementary Table 1.**
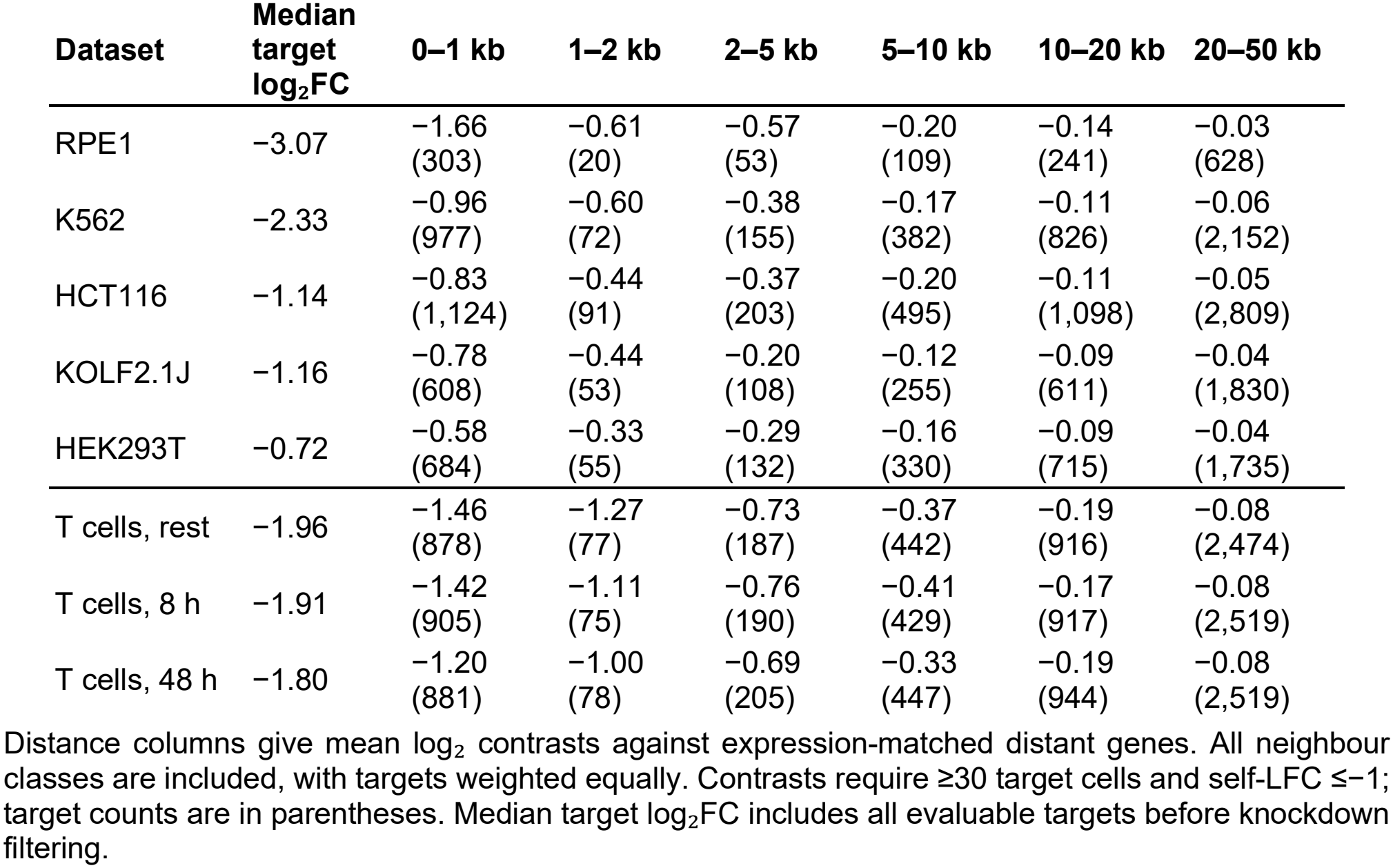
Neighbour expression contrasts by guide distance.

**Supplementary Table 2.**
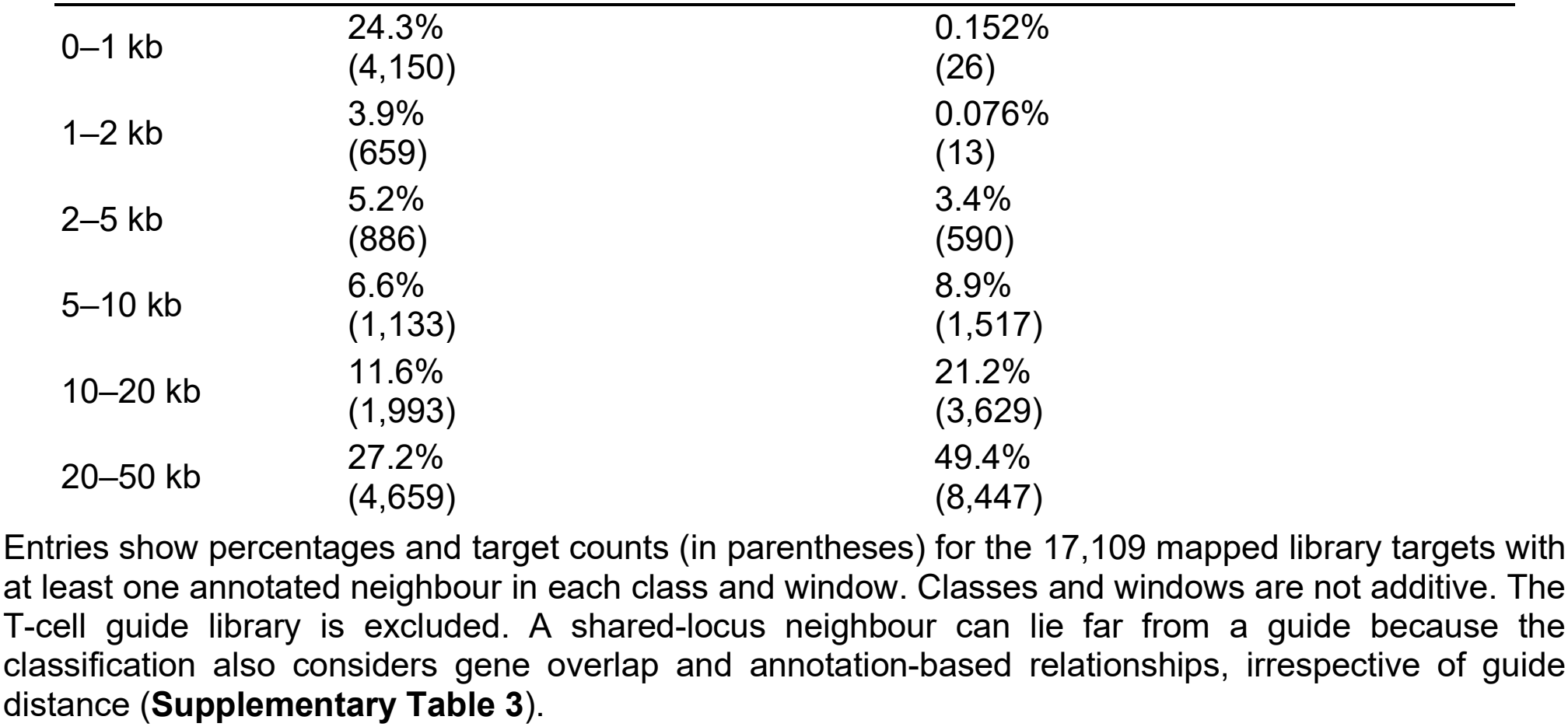
Library targets with annotated neighbours.

**Supplementary Table 3.**
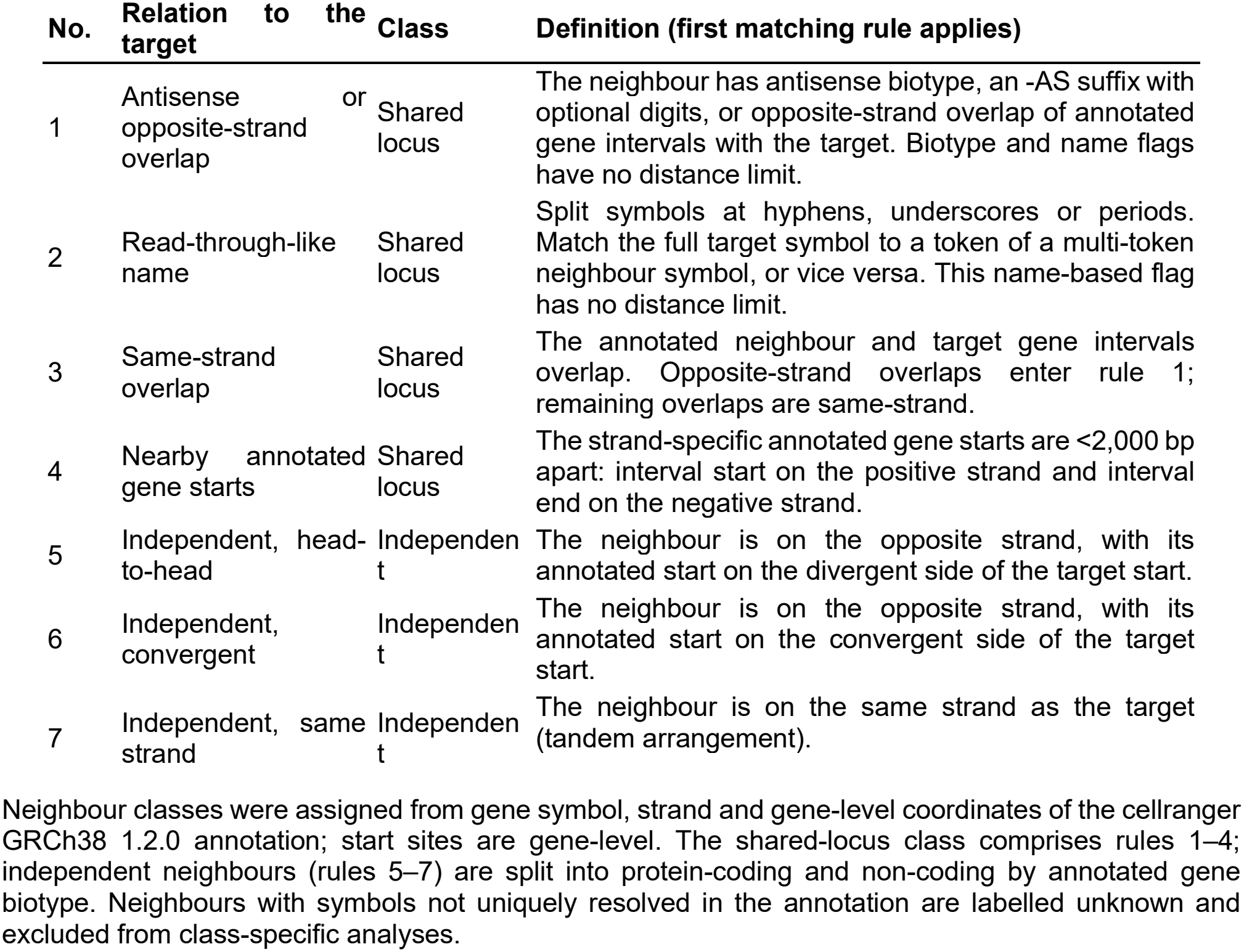
Neighbour classification rules.

**Supplementary Table 4.**
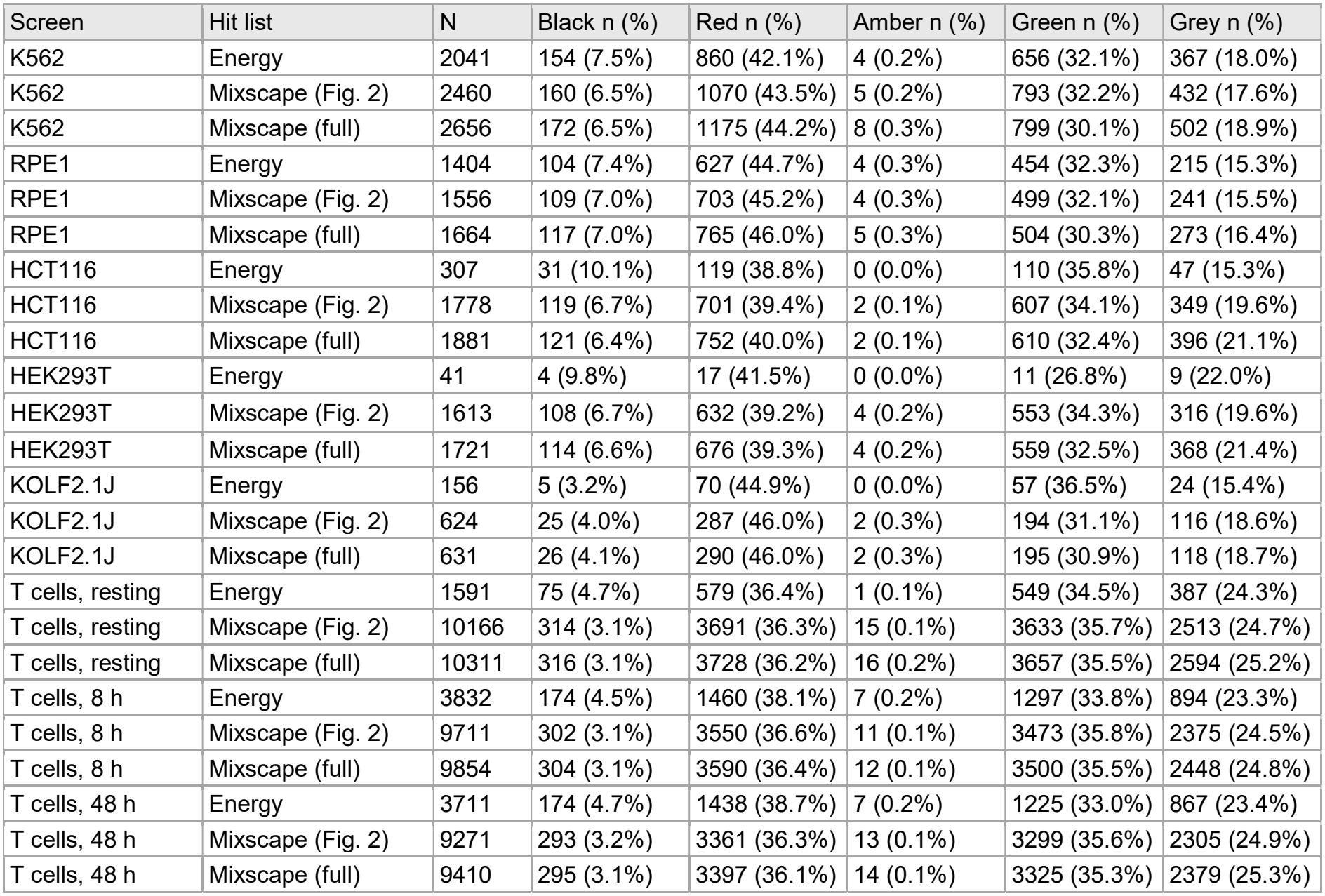
Flag categories for public CRISPRi screen hits. Colour rules are applied in priority order. Black: a common-essential neighbour is ≤1 kb away, or that same neighbour meets an atlas repression cutoff. Red: no black flag, and either a neighbour is ≤1 kb away or any neighbour meets a cutoff. Amber: no black or red flag, and a common-essential neighbour is >1 to 2 kb away. Green: no warning among mapped candidates or no annotated candidate in the lookup window; coverage can be partial. Grey: the target is unresolved or no candidate can be evaluated. For gene-list inputs, the 1-kb rule uses annotated gene TSS-to-TSS distance and is not evidence of measured repression. The atlas cutoffs are a neighbour contrast ≤−0.5 log_2_ fold change relative to matched distal genes, or a relative expression-loss ratio >0.50; each requires at least two eligible datasets per pair. Fig. 2g shows the 16 energy-test and Mixscape (Fig. 2) lists; the eight Mixscape (full) lists are additional rows not shown in Fig. 2g.

### Supplementary Figures

**Supplementary Figure 1.**
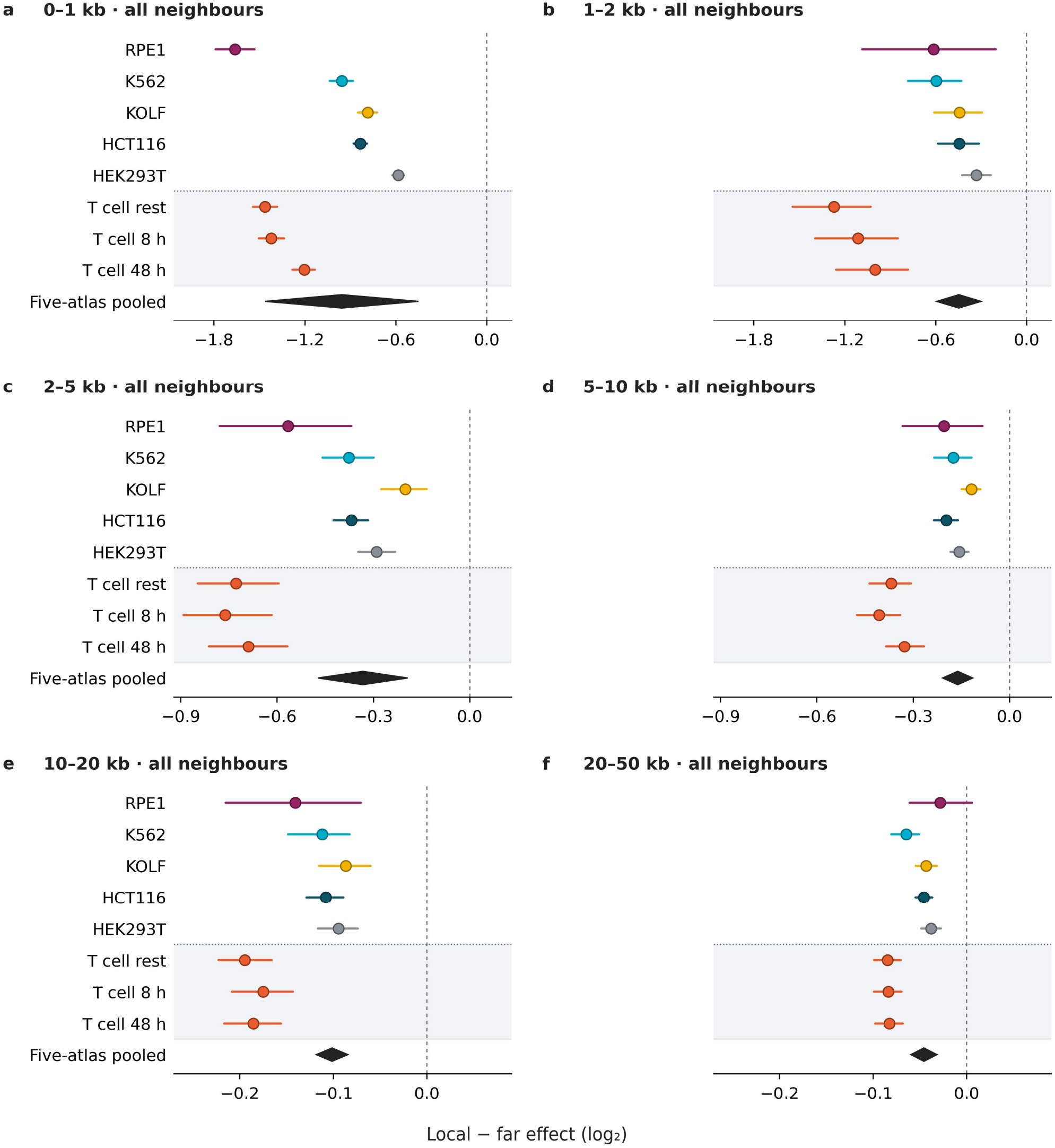
Neighbour knockdown per dataset and distance window. **a–f**, Mean neighbour knockdown, relative to expression-matched distant genes, at 0–1, 1–2, 2–5, 5–10, 10–20 and 20–50 kb from the guide, with 95% locus-bootstrap intervals. Diamonds show the random-effects pool of the five cell-line screens; the T-cell datasets (shaded) are shown separately and not pooled. Only targets with ≥30 cells and self-LFC ≤−1 are included.

**Supplementary Figure 2.**
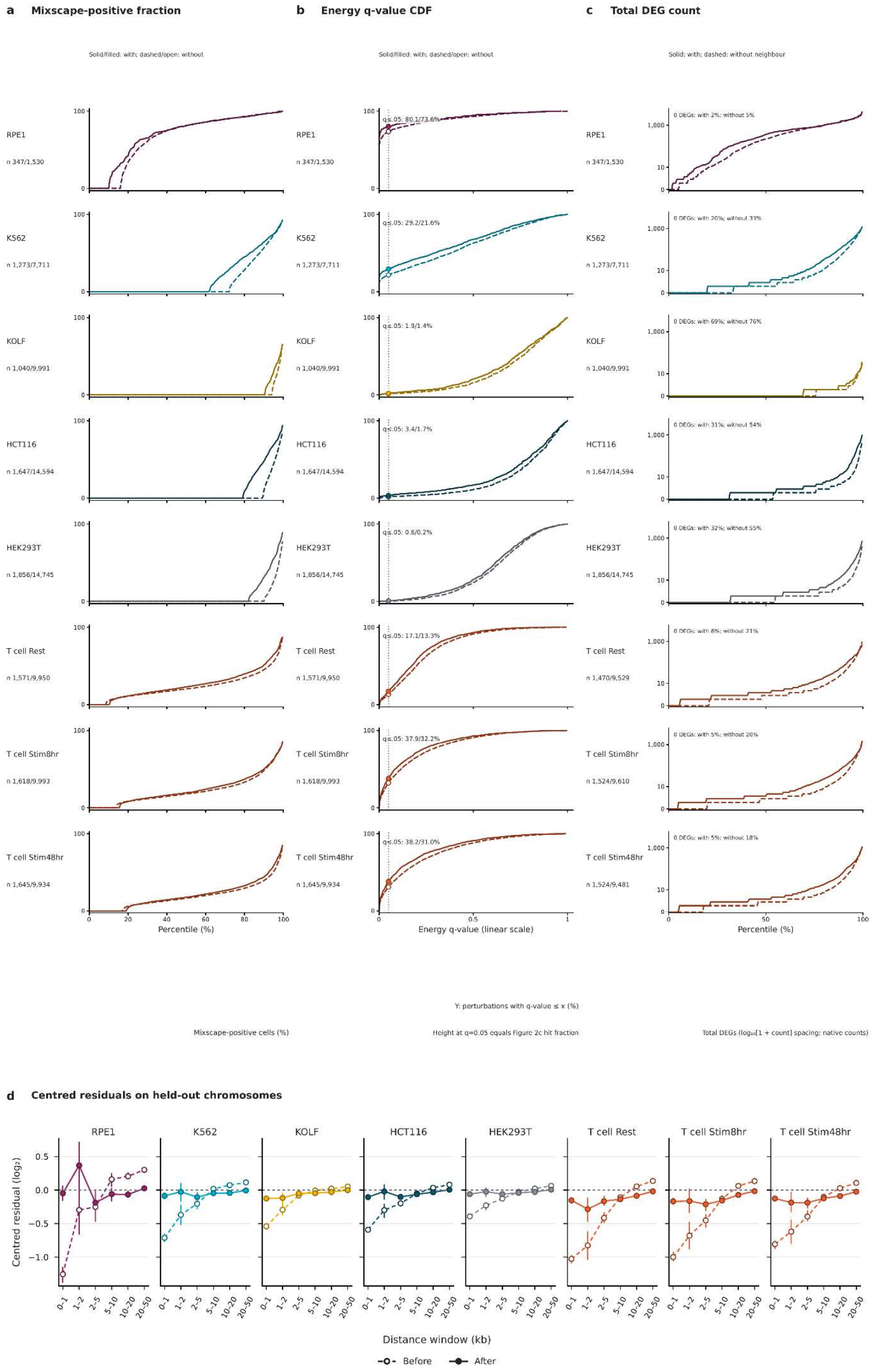
Screen readouts and model residuals in more detail. **a**, Percentage of Mixscape-positive cells per perturbation, with perturbations sorted from lowest to highest. **b**, Cumulative distribution of energy-test q-values. The value at q = 0.05 (dotted line) is the hit fraction shown in Fig. 2c. **c**, Total number of DEGs per perturbation, sorted from lowest to highest. Labels give the percentage of perturbations without any DEG. In a–c, solid lines show targets with and dashed lines targets without an expressed neighbour within 1 kb. **d**, Residual neighbour knockdown on held-out chromosomes before (open, dashed) and after (filled, solid) subtracting the fitted kernel. Before subtraction, distant residuals are slightly positive because the baseline is fitted across all distances, not because distant genes are upregulated. Error bars are 95% locus-bootstrap intervals.

**Supplementary Figure 3.**
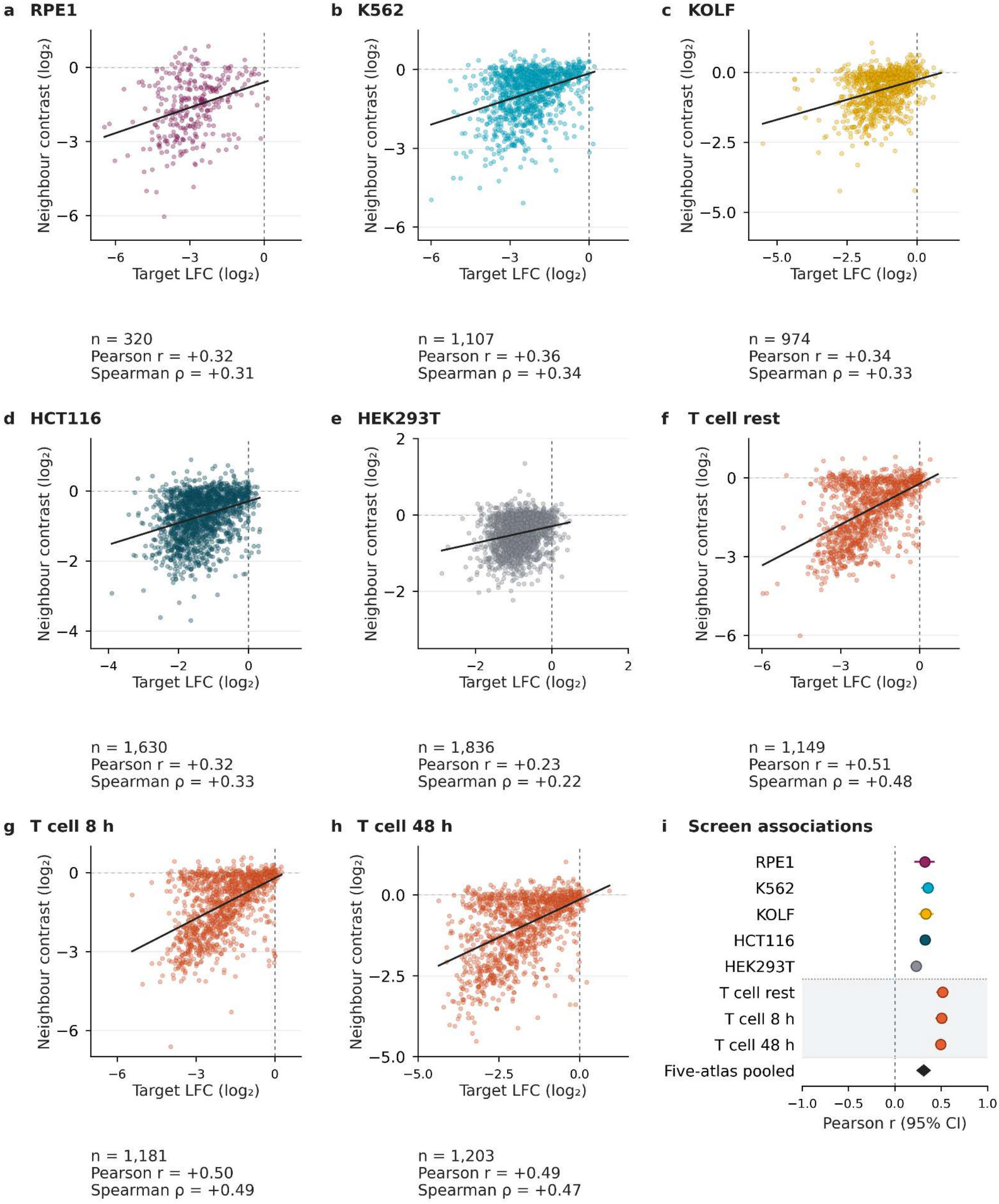
On-target knockdown versus shared-locus neighbour knockdown within 1 kb. **a–h**, Each point is one target, showing its on-target knockdown (self-LFC) against the mean knockdown of its shared-locus neighbours within 1 kb, in RPE1, K562, KOLF2.1J, HCT116, HEK293T and T cells at rest, 8 h and 48 h. All targets are shown, regardless of knockdown strength. Lines are least-squares fits. **i**, Pearson correlation per dataset with 95% locus-bootstrap intervals. The diamond pools the five cell lines; T cells (shaded) are not pooled.

**Supplementary Figure 4.**
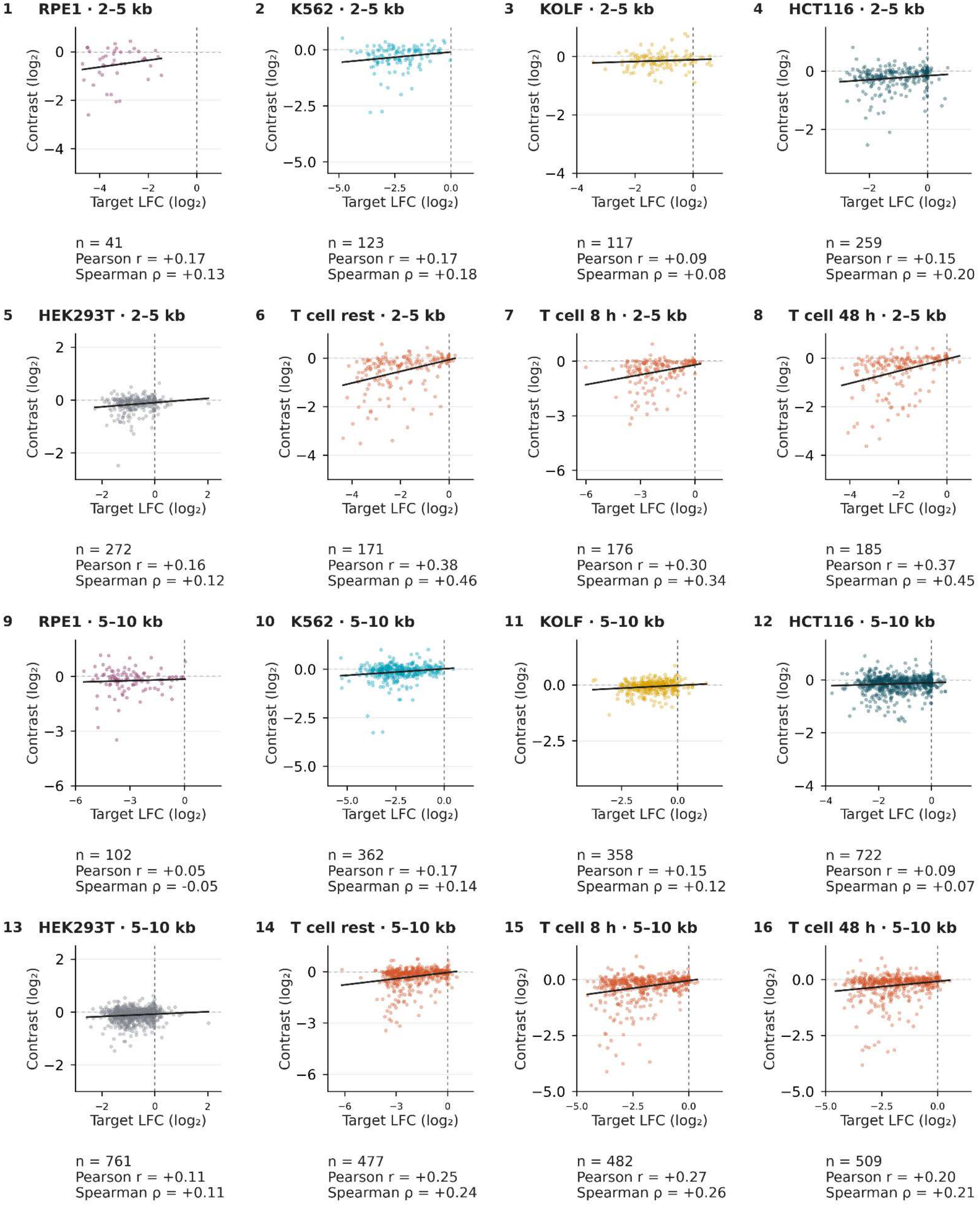
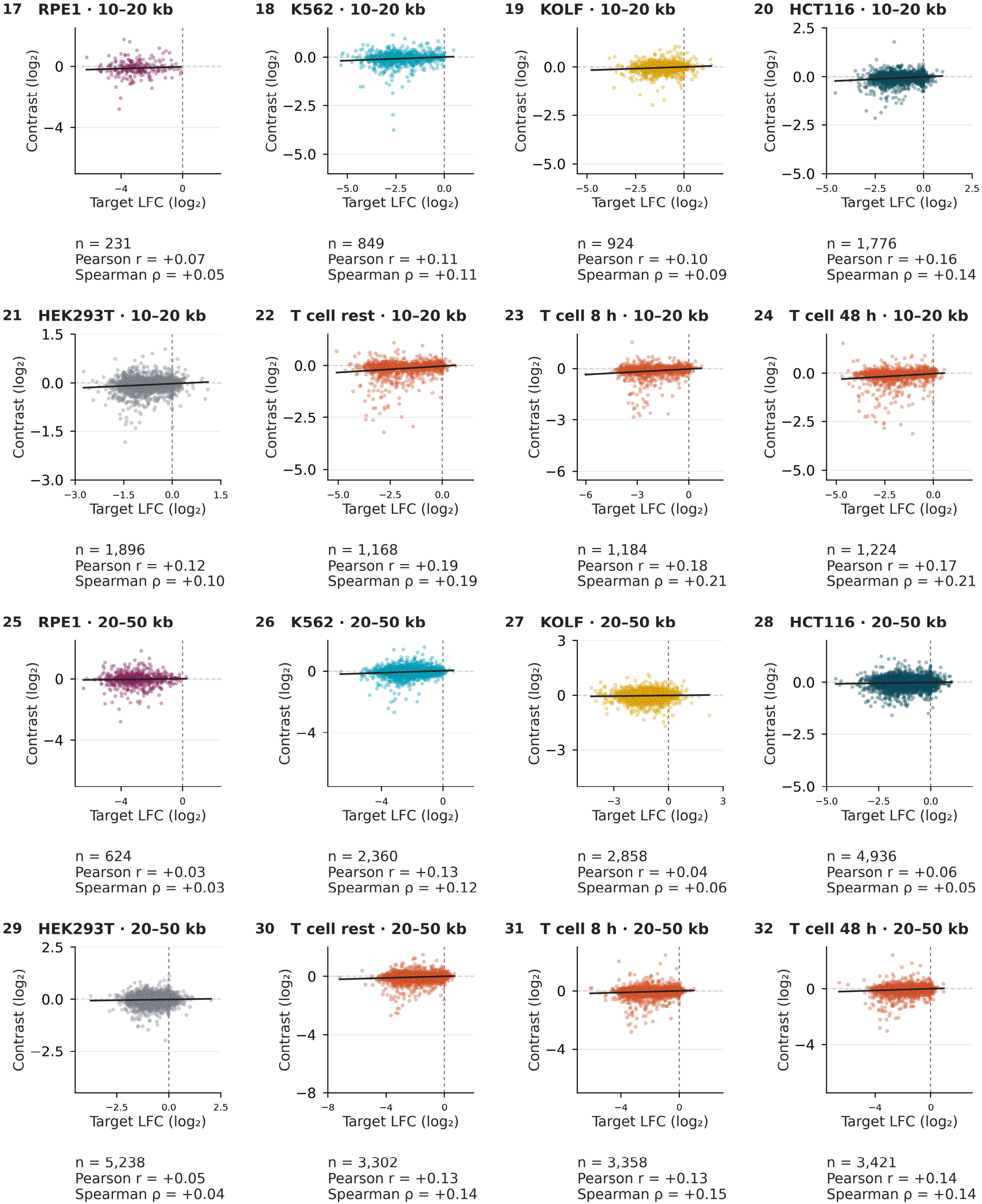
On-target knockdown versus independent coding neighbour knockdown at 2–50 kb. Each point is one target, showing its on-target knockdown (self-LFC) against the mean knockdown of its independent protein-coding neighbours. Panels 1–8, 9–16, 17–24 and 25–32 show neighbours at 2–5, 5–10, 10–20 and 20–50 kb; within each block, panels show RPE1, K562, KOLF2.1J, HCT116, HEK293T and T cells at rest, 8 h and 48 h. All targets are shown, regardless of knockdown strength. Lines are least-squares fits. Within each panel, both axes use the same scale; ranges differ between panels.

**Supplementary Figure 5.**
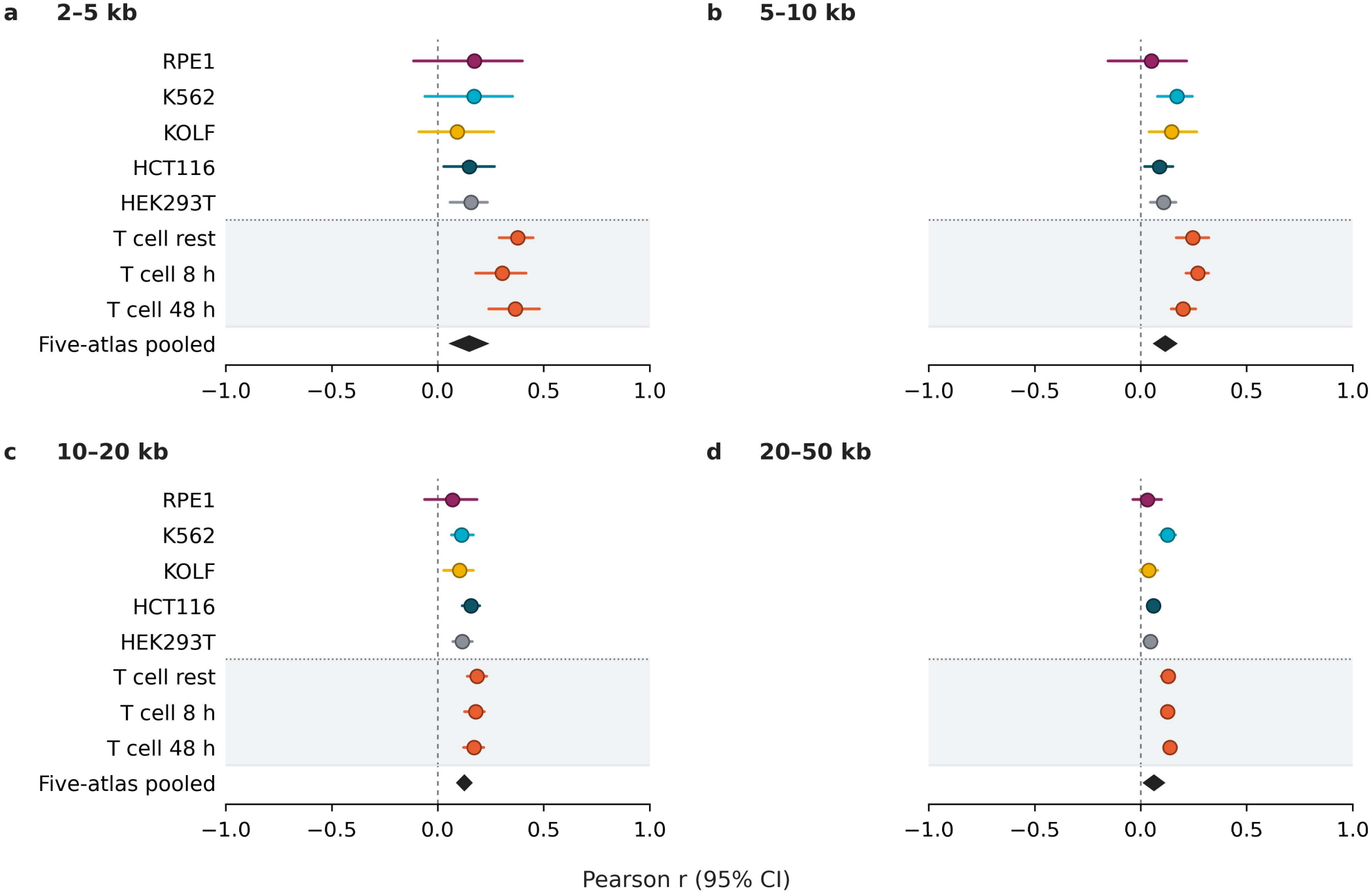
Correlation between on-target and independent coding neighbour knockdown at 2–50 kb. **a–d**, Pearson correlation per dataset between on-target knockdown and mean independent coding neighbour knockdown at 2–5, 5–10, 10–20 and 20–50 kb, with 95% locus-bootstrap intervals. Diamonds pool the five cell lines; T cells (shaded) are not pooled.

**Supplementary Figure 6.**
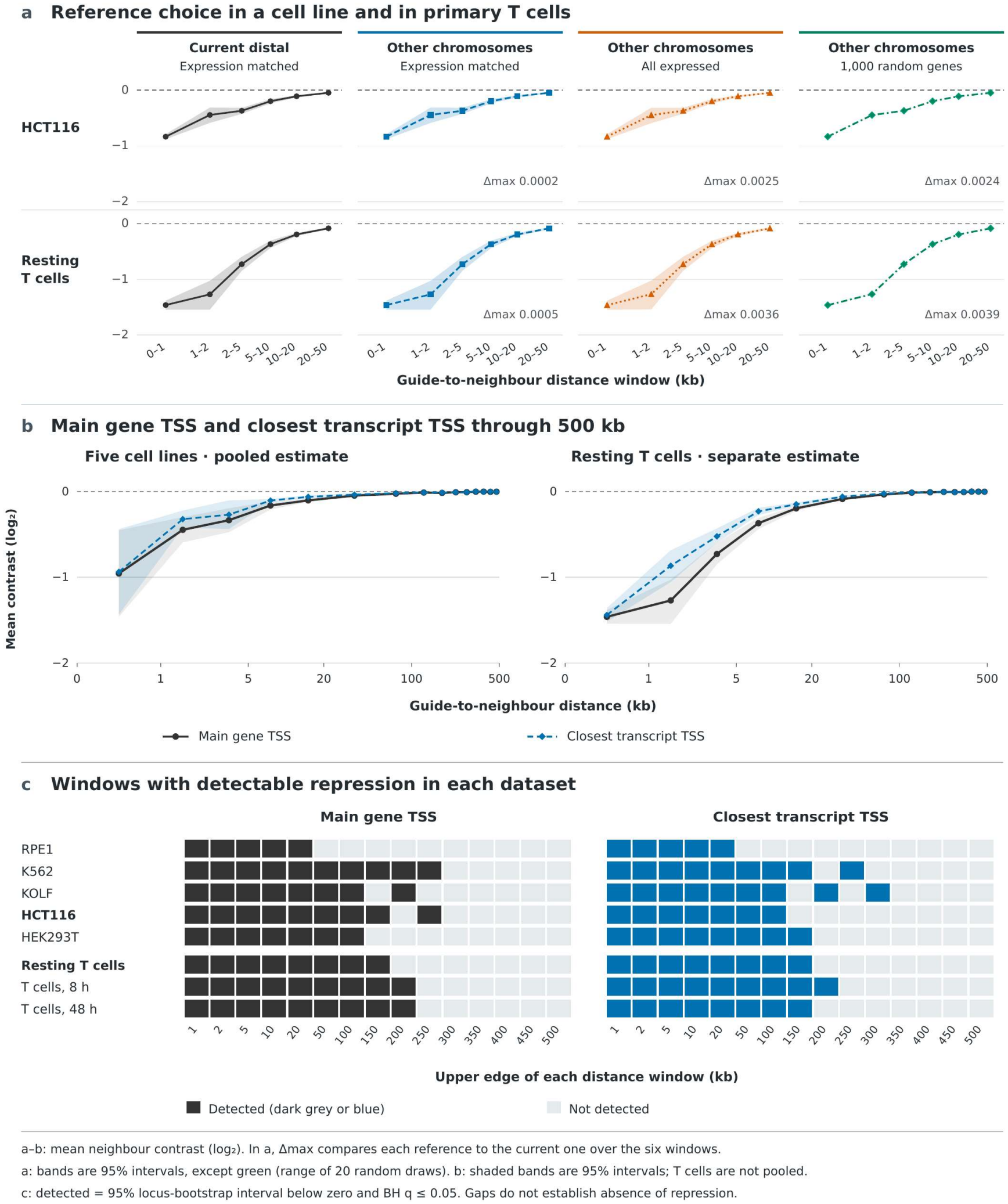
Sensitivity of neighbour repression to reference and distance definition. **a**, HCT116 and resting T-cell estimates in the first six distance windows (through 50 kb). The current reference uses expressed, expression-matched genes on other chromosomes or ≥500 kb from every retained guide. Other columns use only genes on other chromosomes: expression matched, all expressed, or 1,000 drawn at random per perturbation. Shading is the 95% locus-bootstrap interval for the first three references; the last curve and band show the mean and range across 20 random draws, not a confidence interval. Δmax is the largest absolute difference from the current mean over these six windows. **b**, With the same expression-matched other-chromosome reference, both TSS definitions are overlaid: strand-aware gene TSS used in the main analysis (black circles) and closest annotated transcript TSS (blue diamonds). All 15 points are displayed at their window midpoints. Left: the published five-screen random-effects means, with DerSimonian–Laird heterogeneity, modified Hartung–Knapp variance and 95% t intervals. Right: resting T cells alone, with locus-bootstrap intervals. **c**, All eight datasets shown individually. Each tile is one distance window (labelled by upper edge). A dark tile requires the 95% locus-bootstrap interval to be below zero and BH q ≤0.05; BH correction spans eight conditions × 15 windows separately for each distance definition. The full window pattern retains interruptions or later re-detections. A light tile does not establish absence of repression.

**Supplementary Figure 7.**
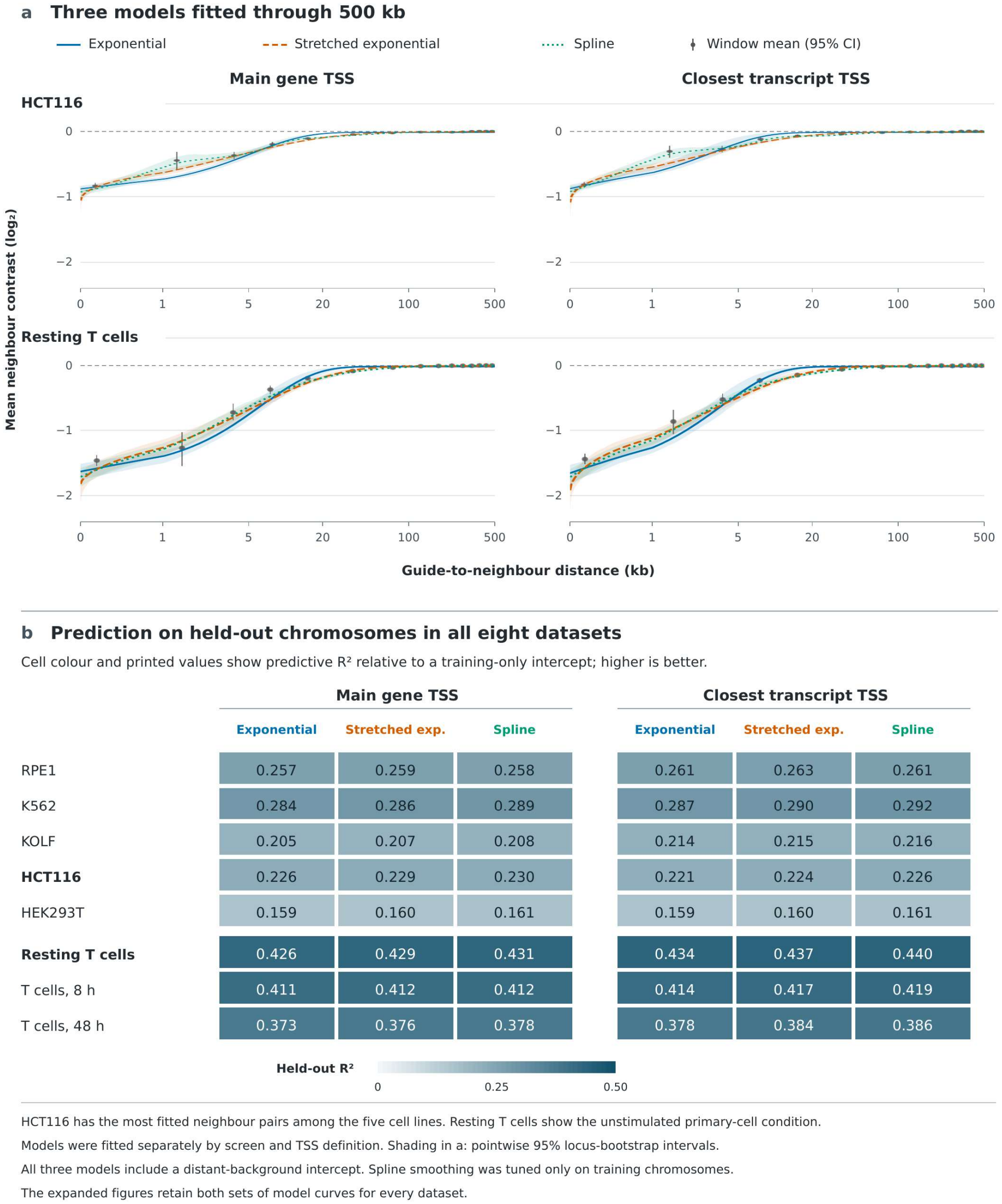
Models of the distance–response relationship. **a**, HCT116 and resting T-cell data are shown for both TSS definitions, against expression-matched genes on other chromosomes. Lines show exponential, stretched-exponential and spline fits to individual pair contrasts through 500 kb, with total pair weight one per target and a fitted distant-background intercept. Bands are pointwise 95% locus-bootstrap intervals, conditional on the selected spline smoothing. Grey points and whiskers show empirical, target-weighted window means and their 95% intervals. All four plots use identical axes. **b**, Held-out predictive R^2^ for every model in every screen, for both definitions; all 48 scores share a single colour scale. R^2^ is evaluated on held-out chromosomes against a training-only intercept. Spline smoothing is tuned within the training chromosomes. Fits and scores are screen-specific, not pooled.

## Author contributions

**Michael Schoeber**: Conceptualization, methodology, investigation, software, data curation, formal analysis, validation, visualization, writing—original draft, and writing—review and editing.

**Ariadna Villanueva**: Software, formal analysis, and writing—review and editing.

**Matthias Anagho-Mattanovich**: Software, formal analysis, and writing—review and editing.

**Venu Thatikonda**: Conceptualization and writing—review and editing.

**Philipp Leippe**: Methodology, formal analysis, and writing—review and editing.

**André F. Rendeiro**: Conceptualization, methodology, supervision, and writing—review and editing. **Giulio Superti-Furga**: Conceptualization, supervision, funding acquisition, project administration, and writing—review and editing.

## Acknowledgements

We thank Viktoriia Kartysh, Eleonora Conti and Patrick Essletzbichler for critical reading of the manuscript. We thank Christoph Bock and Raphael Bednarsky for discussions and valuable suggestions. We thank the IT team at CeMM especially Noah Schrick and Patricia Carey for providing and maintaining the high-performance computing infrastructure. We thank the members of the Superti-Furga group for discussions and feedback.

