## Supplementary_Figures for "Systematic collateral repression challenges gene-level interpretation of CRISPRi screens"

### Supplementary Information

#### Supplementary Tables

##### Supplementary Table 1. Neighbour expression contrasts by guide distance

| Dataset | Median target $\log_2$FC | 0–1 kb | 1–2 kb | 2–5 kb | 5–10 kb | 10–20 kb | 20–50 kb |
| --- | --- | --- | --- | --- | --- | --- | --- |
| RPE1 | −3.07 | −1.66 (303) | −0.61 (20) | −0.57 (53) | −0.20 (109) | −0.14 (241) | −0.03 (628) |
| K562 | −2.33 | −0.96 (977) | −0.60 (72) | −0.38 (155) | −0.17 (382) | −0.11 (826) | −0.06 (2,152) |
| HCT116 | −1.14 | −0.83 (1,124) | −0.44 (91) | −0.37 (203) | −0.20 (495) | −0.11 (1,098) | −0.05 (2,809) |
| KOLF2.1J | −1.16 | −0.78 (608) | −0.44 (53) | −0.20 (108) | −0.12 (255) | −0.09 (611) | −0.04 (1,830) |
| HEK293T | −0.72 | −0.58 (684) | −0.33 (55) | −0.29 (132) | −0.16 (330) | −0.09 (715) | −0.04 (1,735) |
| T cells, rest | −1.96 | −1.46 (878) | −1.27 (77) | −0.73 (187) | −0.37 (442) | −0.19 (916) | −0.08 (2,474) |
| T cells, 8 h | −1.91 | −1.42 (905) | −1.11 (75) | −0.76 (190) | −0.41 (429) | −0.17 (917) | −0.08 (2,519) |
| T cells, 48 h | −1.80 | −1.20 (881) | −1.00 (78) | −0.69 (205) | −0.33 (447) | −0.19 (944) | −0.08 (2,519) |

Distance columns give mean $\log_2$ contrasts against expression-matched distant genes. All neighbour classes are included, with targets weighted equally. Contrasts require ≥30 target cells and self-LFC ≤−1; target counts are in parentheses. Median target $\log_2$FC includes all evaluable targets before knockdown filtering.

##### Supplementary Table 2. Library targets with annotated neighbours

| Distance window | Shared locus | Independent protein-coding |
| --- | --- | --- |
| 0–1 kb | 24.3% (4,150) | 0.152% (26) |
| 1–2 kb | 3.9% (659) | 0.076% (13) |
| 2–5 kb | 5.2% (886) | 3.4% (590) |
| 5–10 kb | 6.6% (1,133) | 8.9% (1,517) |
| 10–20 kb | 11.6% (1,993) | 21.2% (3,629) |
| 20–50 kb | 27.2% (4,659) | 49.4% (8,447) |

Entries show percentages and target counts (in parentheses) for the 17,109 mapped library targets with at least one annotated neighbour in each class and window. Classes and windows are not additive. The T-cell guide library is excluded. A shared-locus neighbour can lie far from a guide because the classification also considers gene overlap and annotation-based relationships, irrespective of guide distance (**Supplementary Table 3**).

**Supplementary Table 3. Neighbour classification rules.**

| No. | Relation to the target | Class | Definition (first matching rule applies) |
| --- | --- | --- | --- |
| 1 | Antisense or opposite-strand overlap | Shared locus | The neighbour has antisense biotype, an -AS suffix with optional digits, or opposite-strand overlap of annotated gene intervals with the target. Biotype and name flags have no distance limit. |
| 2 | Read-through-like name | Shared locus | Split symbols at hyphens, underscores or periods. Match the full target symbol to a token of a multi-token neighbour symbol, or vice versa. This name-based flag has no distance limit. |
| 3 | Same-strand overlap | Shared locus | The annotated neighbour and target gene intervals overlap. Opposite-strand overlaps enter rule 1; remaining overlaps are same-strand. |
| 4 | Nearby annotated gene starts | Shared locus | The strand-specific annotated gene starts are <2,000 bp apart: interval start on the positive strand and interval end on the negative strand. |
| 5 | Independent, head-to-head | Independent | The neighbour is on the opposite strand, with its annotated start on the divergent side of the target start. |
| 6 | Independent, convergent | Independent | The neighbour is on the opposite strand, with its annotated start on the convergent side of the target start. |
| 7 | Independent, same strand | Independent | The neighbour is on the same strand as the target (tandem arrangement). |

Neighbour classes were assigned from gene symbol, strand and gene-level coordinates of the cellranger GRCh38 1.2.0 annotation; start sites are gene-level. The shared-locus class comprises rules 1–4; independent neighbours (rules 5–7) are split into protein-coding and non-coding by annotated gene biotype. Neighbours with symbols not uniquely resolved in the annotation are labelled unknown and excluded from class-specific analyses.

### Supplementary Table 4. Flag categories for public CRISPRi screen hits

Colour rules are applied in priority order.

Black: a common-essential neighbour is ≤1 kb away, or that same neighbour meets an atlas repression cutoff.

Red: no black flag, and either a neighbour is ≤1 kb away or any neighbour meets a cutoff.

Amber: no black or red flag, and a common-essential neighbour is >1 to 2 kb away.

Green: no warning among mapped candidates or no annotated candidate in the lookup window; coverage can be partial.

Grey: the target is unresolved or no candidate can be evaluated.

For gene-list inputs, the 1-kb rule uses annotated gene TSS-to-TSS distance and is not evidence of measured repression. The atlas cutoffs are a neighbour contrast ≤−0.5 $\log_2$ fold change relative to matched distal genes, or a relative expression-loss ratio >0.50; each requires at least two eligible datasets per pair. Fig. 2g shows the 16 energy-test and Mixscape (Fig. 2) lists; the eight Mixscape (full) lists are additional rows not shown in Fig. 2g.

| Screen | Hit list | N | Black n (%) | Red n (%) | Amber n (%) | Green n (%) | Grey n (%) |
|---|---|---|---|---|---|---|---|
| K562 | Energy | 2041 | 154 (7.5%) | 860 (42.1%) | 4 (0.2%) | 656 (32.1%) | 367 (18.0%) |
| K562 | Mixscape (Fig. 2) | 2460 | 160 (6.5%) | 1070 (43.5%) | 5 (0.2%) | 793 (32.2%) | 432 (17.6%) |
| K562 | Mixscape (full) | 2656 | 172 (6.5%) | 1175 (44.2%) | 8 (0.3%) | 799 (30.1%) | 502 (18.9%) |
| RPE1 | Energy | 1404 | 104 (7.4%) | 627 (44.7%) | 4 (0.3%) | 454 (32.3%) | 215 (15.3%) |
| RPE1 | Mixscape (Fig. 2) | 1556 | 109 (7.0%) | 703 (45.2%) | 4 (0.3%) | 499 (32.1%) | 241 (15.5%) |
| RPE1 | Mixscape (full) | 1664 | 117 (7.0%) | 765 (46.0%) | 5 (0.3%) | 504 (30.3%) | 273 (16.4%) |
| HCT116 | Energy | 307 | 31 (10.1%) | 119 (38.8%) | 0 (0.0%) | 110 (35.8%) | 47 (15.3%) |
| HCT116 | Mixscape (Fig. 2) | 1778 | 119 (6.7%) | 701 (39.4%) | 2 (0.1%) | 607 (34.1%) | 349 (19.6%) |
| HCT116 | Mixscape (full) | 1881 | 121 (6.4%) | 752 (40.0%) | 2 (0.1%) | 610 (32.4%) | 396 (21.1%) |
| HEK293T | Energy | 41 | 4 (9.8%) | 17 (41.5%) | 0 (0.0%) | 11 (26.8%) | 9 (22.0%) |
| HEK293T | Mixscape (Fig. 2) | 1613 | 108 (6.7%) | 632 (39.2%) | 4 (0.2%) | 553 (34.3%) | 316 (19.6%) |
| HEK293T | Mixscape (full) | 1721 | 114 (6.6%) | 676 (39.3%) | 4 (0.2%) | 559 (32.5%) | 368 (21.4%) |
| KOLF2.1J | Energy | 156 | 5 (3.2%) | 70 (44.9%) | 0 (0.0%) | 57 (36.5%) | 24 (15.4%) |
| KOLF2.1J | Mixscape (Fig. 2) | 624 | 25 (4.0%) | 287 (46.0%) | 2 (0.3%) | 194 (31.1%) | 116 (18.6%) |
| KOLF2.1J | Mixscape (full) | 631 | 26 (4.1%) | 290 (46.0%) | 2 (0.3%) | 195 (30.9%) | 118 (18.7%) |
| T cells, resting | Energy | 1591 | 75 (4.7%) | 579 (36.4%) | 1 (0.1%) | 549 (34.5%) | 387 (24.3%) |
| T cells, resting | Mixscape (Fig. 2) | 10166 | 314 (3.1%) | 3691 (36.3%) | 15 (0.1%) | 3633 (35.7%) | 2513 (24.7%) |
| T cells, resting | Mixscape (full) | 10311 | 316 (3.1%) | 3728 (36.2%) | 16 (0.2%) | 3657 (35.5%) | 2594 (25.2%) |
| T cells, 8 h | Energy | 3832 | 174 (4.5%) | 1460 (38.1%) | 7 (0.2%) | 1297 (33.8%) | 894 (23.3%) |
| T cells, 8 h | Mixscape (Fig. 2) | 9711 | 302 (3.1%) | 3550 (36.6%) | 11 (0.1%) | 3473 (35.8%) | 2375 (24.5%) |
| T cells, 8 h | Mixscape (full) | 9854 | 304 (3.1%) | 3590 (36.4%) | 12 (0.1%) | 3500 (35.5%) | 2448 (24.8%) |
| T cells, 48 h | Energy | 3711 | 174 (4.7%) | 1438 (38.7%) | 7 (0.2%) | 1225 (33.0%) | 867 (23.4%) |
| T cells, 48 h | Mixscape (Fig. 2) | 9271 | 293 (3.2%) | 3361 (36.3%) | 13 (0.1%) | 3299 (35.6%) | 2305 (24.9%) |
| T cells, 48 h | Mixscape (full) | 9410 | 295 (3.1%) | 3397 (36.1%) | 14 (0.1%) | 3325 (35.3%) | 2379 (25.3%) |

### Supplementary Figures

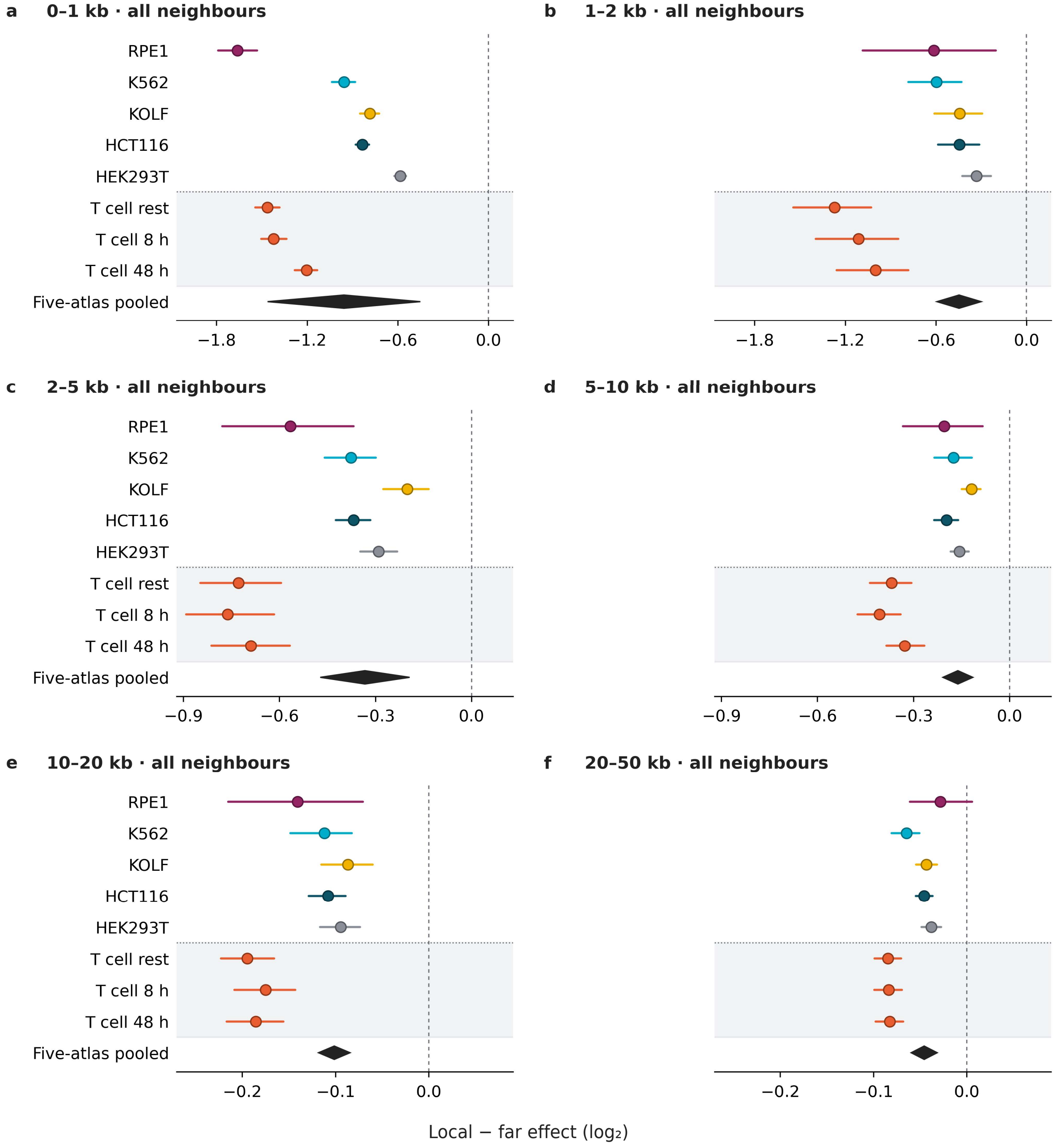


**Supplementary Figure 1. Neighbour knockdown per dataset and distance window. a–f**, Mean neighbour knockdown, relative to expression-matched distant genes, at 0–1, 1–2, 2–5, 5–10, 10–20 and 20–50 kb from the guide, with 95% locus-bootstrap intervals. Diamonds show the random-effects pool of the five cell-line screens; the T-cell datasets (shaded) are shown separately and not pooled. Only targets with ≥30 cells and self-LFC ≤−1 are included.

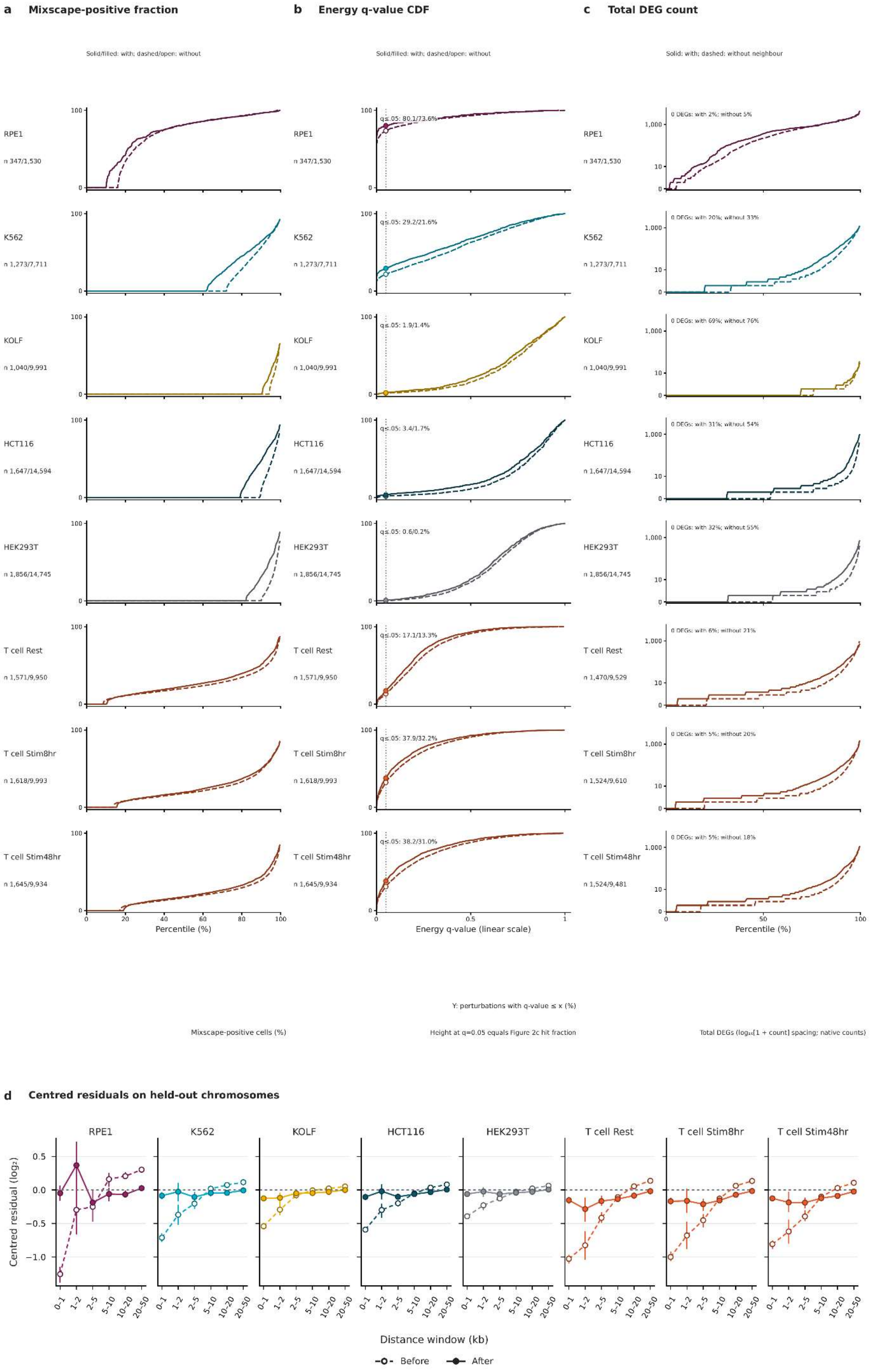


**Supplementary Figure 2. Screen readouts and model residuals in more detail.** **a**, Percentage of Mixscape-positive cells per perturbation, with perturbations sorted from lowest to highest. **b**, Cumulative distribution of energy-test q-values. The value at $q = 0.05$ (dotted line) is the hit fraction shown in Fig. 2c. **c**, Total number of DEGs per perturbation, sorted from lowest to highest. Labels give the percentage of perturbations without any DEG. In a–c, solid lines show targets with and dashed lines targets without an expressed neighbour within 1 kb. **d**, Residual neighbour knockdown on held-out chromosomes before (open, dashed) and after (filled, solid) subtracting the fitted kernel. Before subtraction, distant residuals are slightly positive because the baseline is fitted across all distances, not because distant genes are upregulated. Error bars are 95% locus-bootstrap intervals.

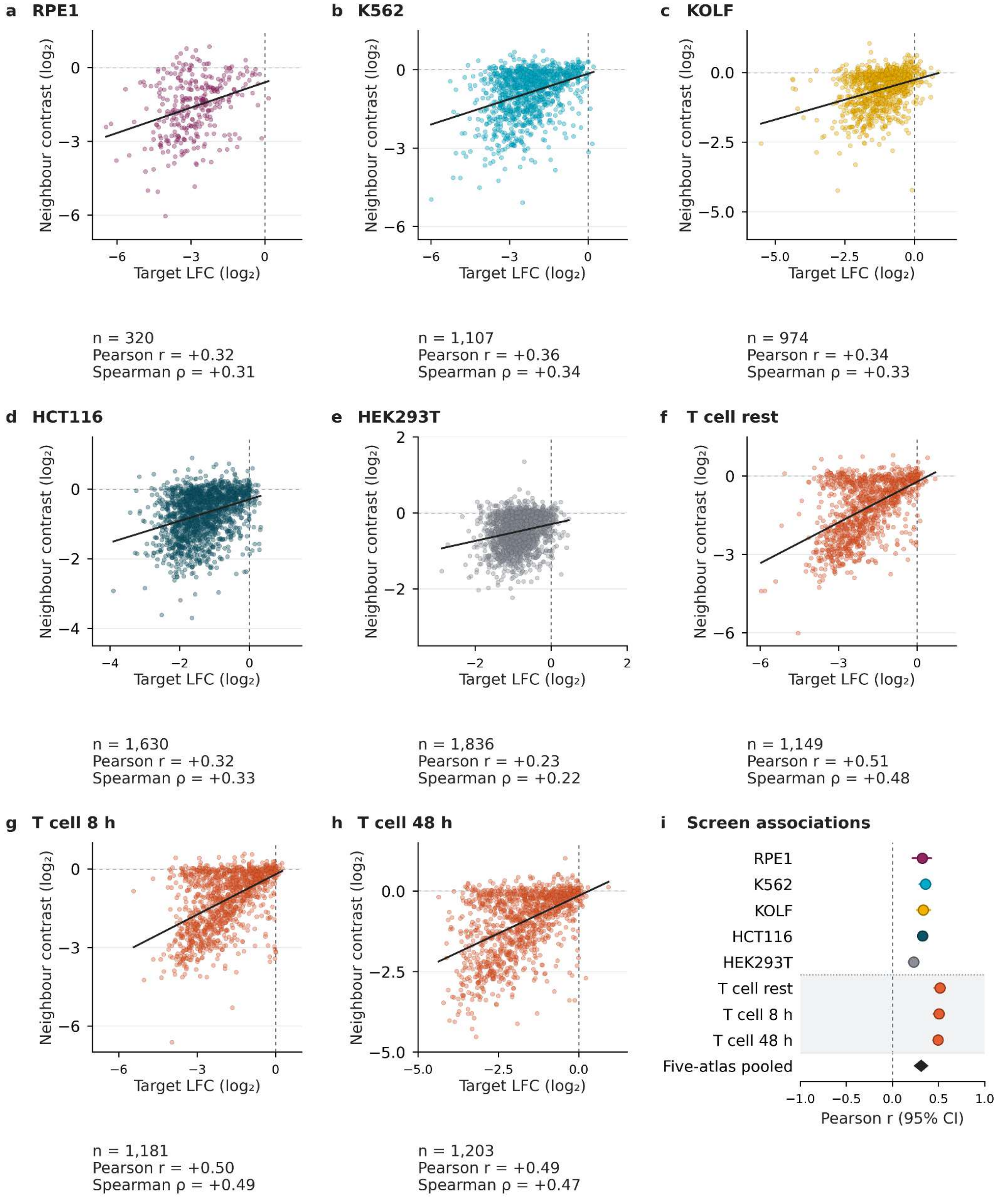


**Supplementary Figure 3. On-target knockdown versus shared-locus neighbour knockdown within 1 kb.** **a–h**, Each point is one target, showing its on-target knockdown (self-LFC) against the mean knockdown of its shared-locus neighbours within 1 kb, in RPE1, K562, KOLF2.1J, HCT116, HEK293T and T cells at rest, 8 h and 48 h. All targets are shown, regardless of knockdown strength. Lines are least-squares fits. **i**, Pearson correlation per dataset with 95% locus-bootstrap intervals. The diamond pools the five cell lines; T cells (shaded) are not pooled.

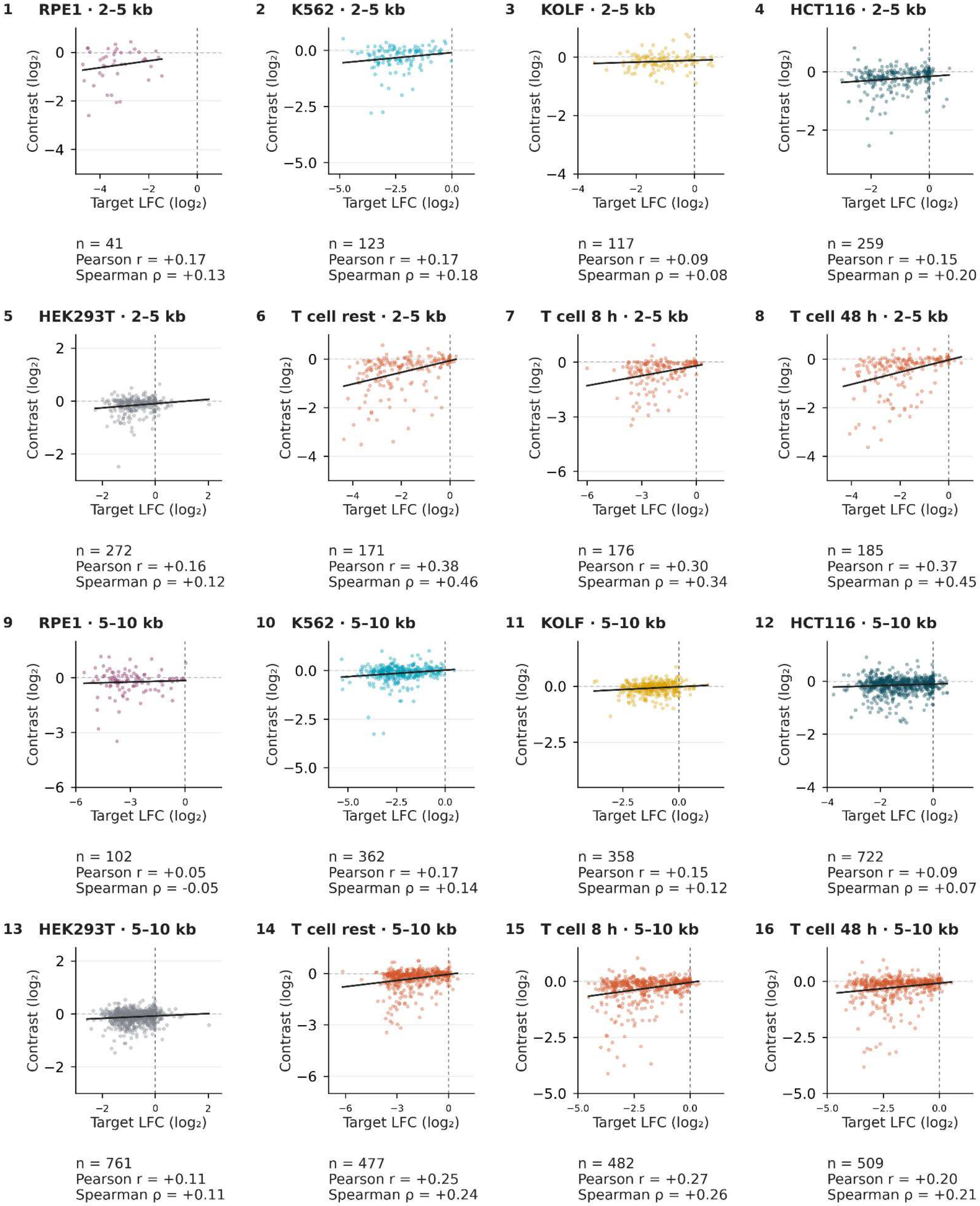


1 RPE1 · 2–5 kb
Contrast (log₂): 0, −2, −4
Target LFC (log₂): −4, −2, 0
n = 41
Pearson r = +0.17
Spearman ρ = +0.13

2 K562 · 2–5 kb
Contrast (log₂): 0.0, −2.5, −5.0
Target LFC (log₂): −5.0, −2.5, 0.0
n = 123
Pearson r = +0.17
Spearman ρ = +0.18

3 KOLF · 2–5 kb
Contrast (log₂): 0, −2, −4
Target LFC (log₂): −4, −2, 0
n = 117
Pearson r = +0.09
Spearman ρ = +0.08

4 HCT116 · 2–5 kb
Contrast (log₂): 0, −2
Target LFC (log₂): −2, 0
n = 259
Pearson r = +0.15
Spearman ρ = +0.20

5 HEK293T · 2–5 kb
Contrast (log₂): 2, 0, −2
Target LFC (log₂): −2, 0, 2
n = 272
Pearson r = +0.16
Spearman ρ = +0.12

6 T cell rest · 2–5 kb
Contrast (log₂): 0, −2, −4
Target LFC (log₂): −4, −2, 0
n = 171
Pearson r = +0.38
Spearman ρ = +0.46

7 T cell 8 h · 2–5 kb
Contrast (log₂): 0, −3, −6
Target LFC (log₂): −6, −3, 0
n = 176
Pearson r = +0.30
Spearman ρ = +0.34

8 T cell 48 h · 2–5 kb
Contrast (log₂): 0, −2, −4
Target LFC (log₂): −4, −2, 0
n = 185
Pearson r = +0.37
Spearman ρ = +0.45

9 RPE1 · 5–10 kb
Contrast (log₂): 0, −3, −6
Target LFC (log₂): −6, −3, 0
n = 102
Pearson r = +0.05
Spearman ρ = -0.05

10 K562 · 5–10 kb
Contrast (log₂): 0.0, −2.5, −5.0
Target LFC (log₂): −5.0, −2.5, 0.0
n = 362
Pearson r = +0.17
Spearman ρ = +0.14

11 KOLF · 5–10 kb
Contrast (log₂): 0.0, −2.5
Target LFC (log₂): −2.5, 0.0
n = 358
Pearson r = +0.15
Spearman ρ = +0.12

12 HCT116 · 5–10 kb
Contrast (log₂): 0, −2, −4
Target LFC (log₂): −4, −2, 0
n = 722
Pearson r = +0.09
Spearman ρ = +0.07

13 HEK293T · 5–10 kb
Contrast (log₂): 2, 0, −2
Target LFC (log₂): −2, 0, 2
n = 761
Pearson r = +0.11
Spearman ρ = +0.11

14 T cell rest · 5–10 kb
Contrast (log₂): 0, −3, −6
Target LFC (log₂): −6, −3, 0
n = 477
Pearson r = +0.25
Spearman ρ = +0.24

15 T cell 8 h · 5–10 kb
Contrast (log₂): 0.0, −2.5, −5.0
Target LFC (log₂): −5.0, −2.5, 0.0
n = 482
Pearson r = +0.27
Spearman ρ = +0.26

16 T cell 48 h · 5–10 kb
Contrast (log₂): 0.0, −2.5, −5.0
Target LFC (log₂): −5.0, −2.5, 0.0
n = 509
Pearson r = +0.20
Spearman ρ = +0.21

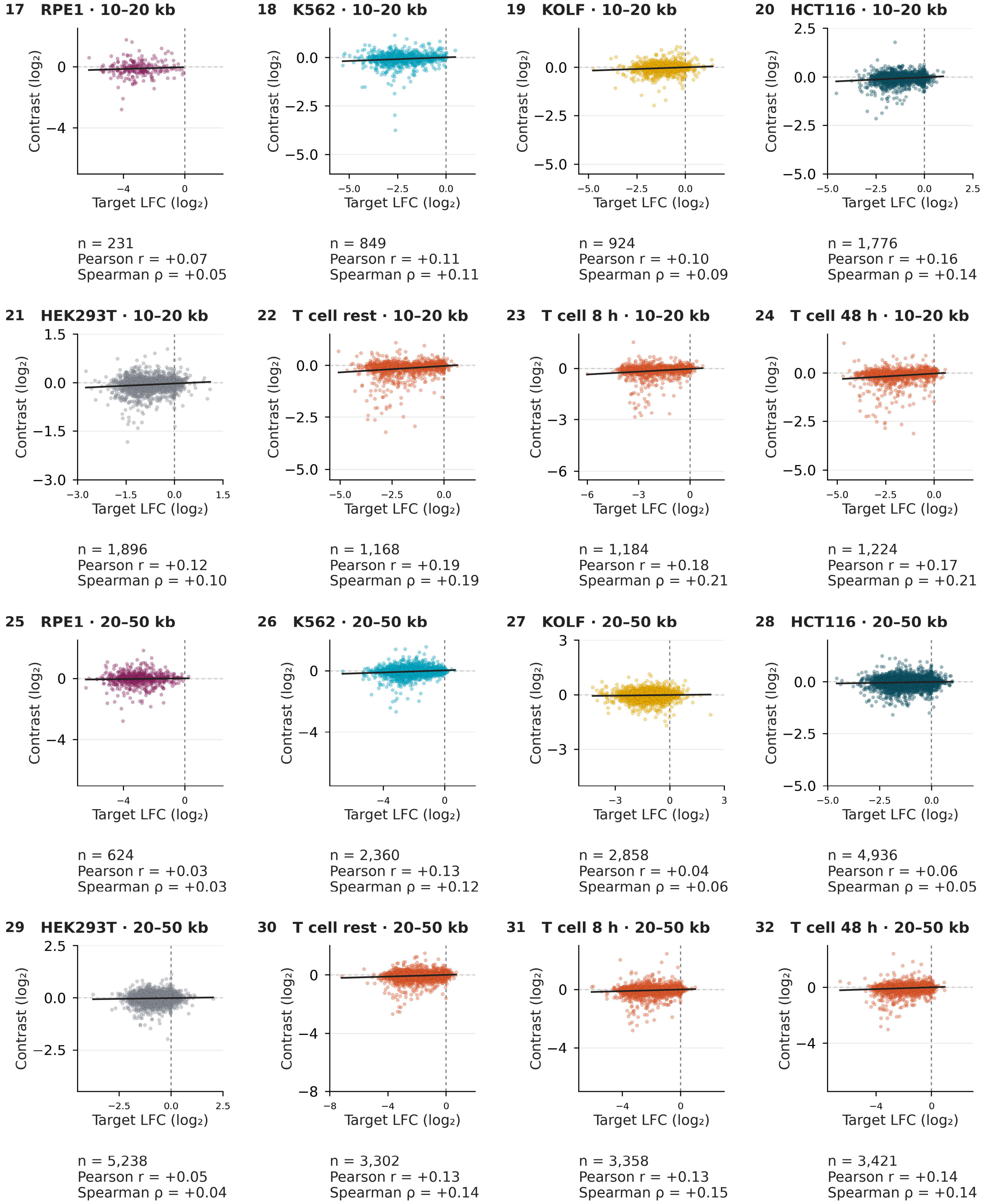


**Supplementary Figure 4. On-target knockdown versus independent coding neighbour knockdown at 2–50 kb.** Each point is one target, showing its on-target knockdown (self-LFC) against the mean knockdown of its independent protein-coding neighbours. Panels 1–8, 9–16, 17–24 and 25–32 show neighbours at 2–5, 5–10, 10–20 and 20–50 kb; within each block, panels show RPE1, K562, KOLF2.1J, HCT116, HEK293T and T cells at rest, 8 h and 48 h. All targets are shown, regardless of knockdown strength. Lines are least-squares fits. Within each panel, both axes use the same scale; ranges differ between panels.

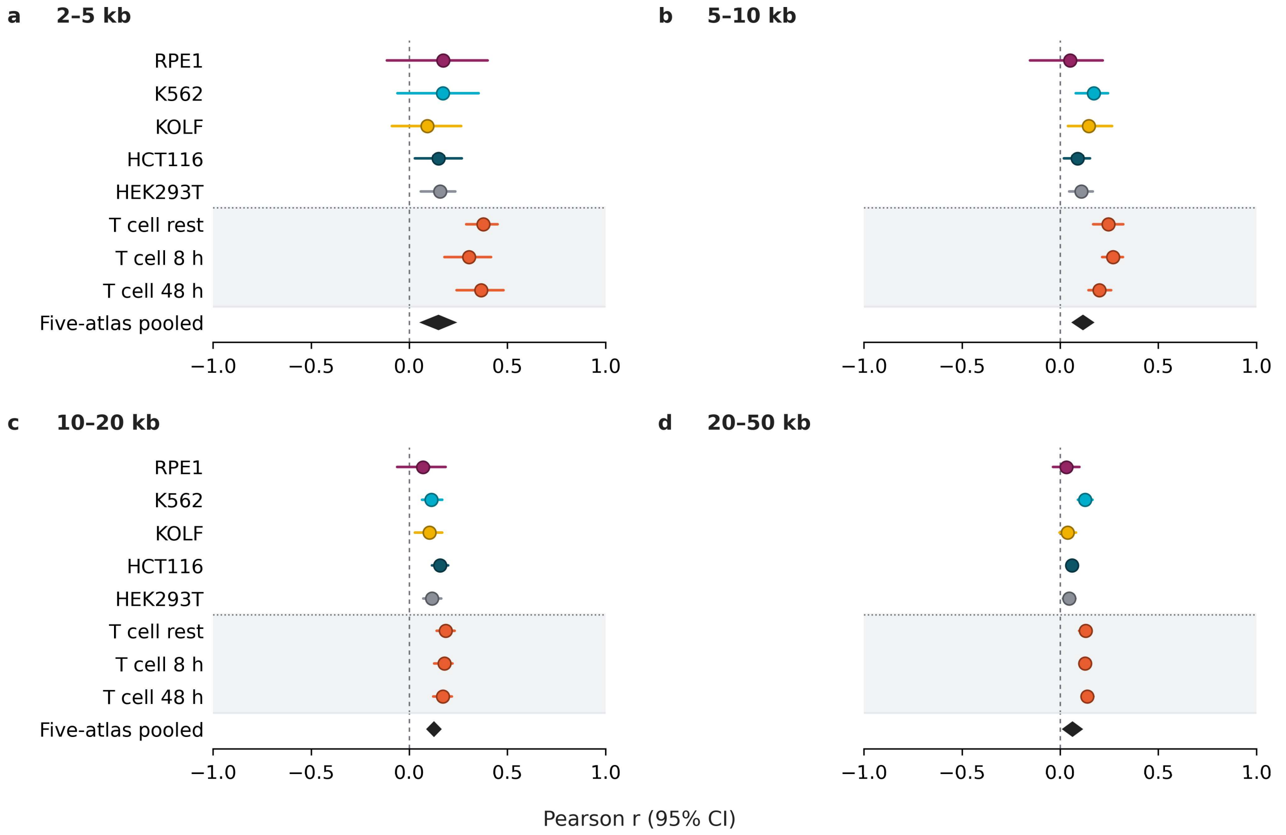


**Supplementary Figure 5. Correlation between on-target and independent coding neighbour knockdown at 2–50 kb. a–d**, Pearson correlation per dataset between on-target knockdown and mean independent coding neighbour knockdown at 2–5, 5–10, 10–20 and 20–50 kb, with 95% locus-bootstrap intervals. Diamonds pool the five cell lines; T cells (shaded) are not pooled.

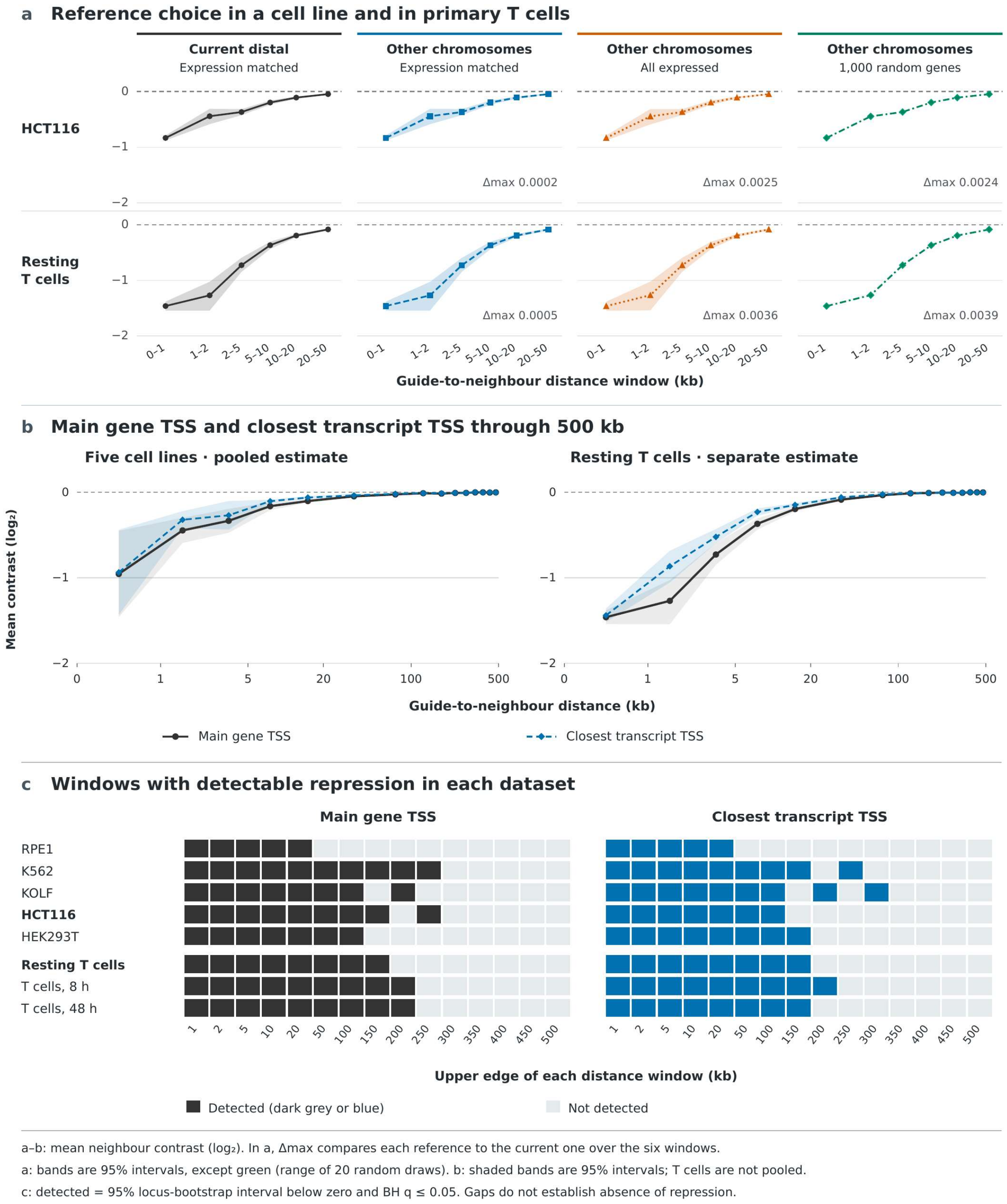


**Supplementary Figure 6. Sensitivity of neighbour repression to reference and distance definition.** **a**, HCT116 and resting T-cell estimates in the first six distance windows (through 50 kb). The current reference uses expressed, expression-matched genes on other chromosomes or ≥500 kb from every retained guide. Other columns use only genes on other chromosomes: expression matched, all expressed, or 1,000 drawn at random per perturbation. Shading is the 95% locus-bootstrap interval for the first three references; the last curve and band show the mean and range across 20 random draws, not a confidence interval. Δmax is the largest absolute difference from the current mean over these six windows. **b**, With the same expression-matched other-chromosome reference, both TSS definitions are overlaid: strand-aware gene TSS used in the main analysis (black circles) and closest annotated transcript TSS (blue diamonds). All 15 points are displayed at their window midpoints. Left: the published five-screen random-effects means, with DerSimonian–Laird heterogeneity, modified Hartung–Knapp variance and 95% t intervals. Right: resting T cells alone, with locus-bootstrap intervals. **c**, All eight datasets shown individually. Each tile is one distance window (labelled by upper edge). A dark tile requires the 95% locus-bootstrap interval to be below zero and BH q ≤0.05; BH correction spans eight conditions × 15 windows separately for each distance definition. The full window pattern retains interruptions or later re-detections. A light tile does not establish absence of repression.

#### a Three models fitted through 500 kb

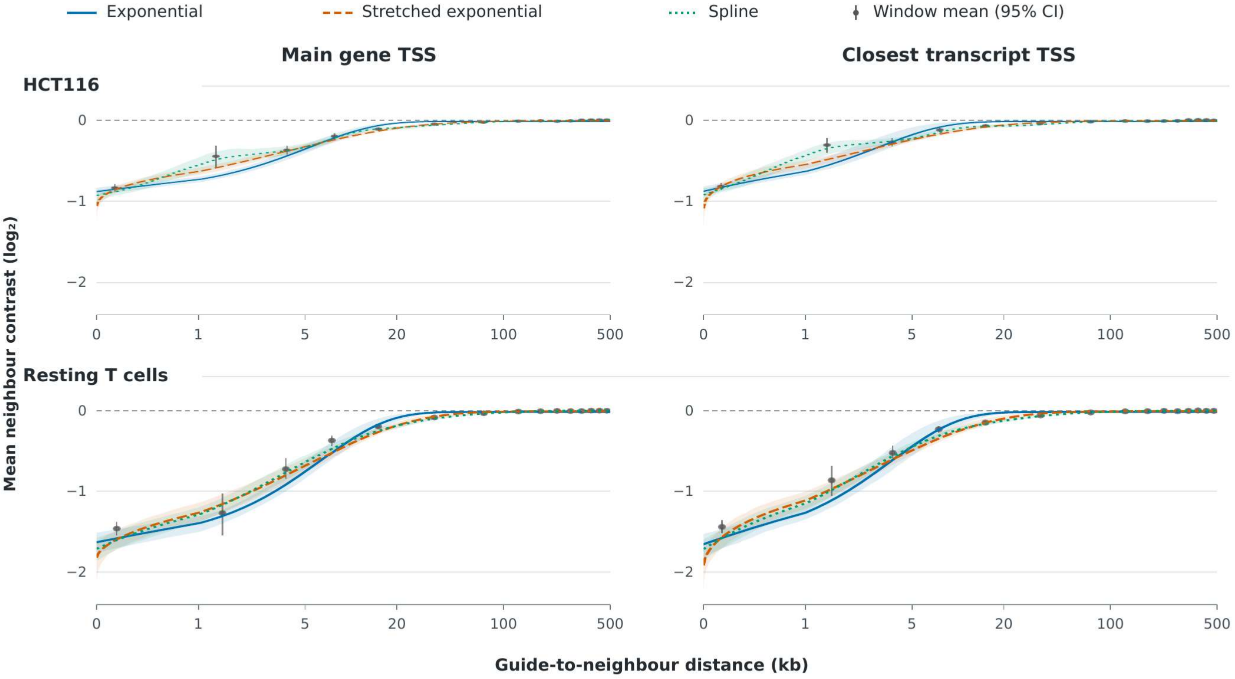



#### b Prediction on held-out chromosomes in all eight datasets

Cell colour and printed values show predictive $R^2$ relative to a training-only intercept; higher is better.

| | Main gene TSS | | | Closest transcript TSS | | |
| --- | --- | --- | --- | --- | --- | --- |
| | **Exponential** | **Stretched exp.** | **Spline** | **Exponential** | **Stretched exp.** | **Spline** |
| RPE1 | 0.257 | 0.259 | 0.258 | 0.261 | 0.263 | 0.261 |
| K562 | 0.284 | 0.286 | 0.289 | 0.287 | 0.290 | 0.292 |
| KOLF | 0.205 | 0.207 | 0.208 | 0.214 | 0.215 | 0.216 |
| **HCT116** | 0.226 | 0.229 | 0.230 | 0.221 | 0.224 | 0.226 |
| HEK293T | 0.159 | 0.160 | 0.161 | 0.159 | 0.160 | 0.161 |
| **Resting T cells** | 0.426 | 0.429 | 0.431 | 0.434 | 0.437 | 0.440 |
| T cells, 8 h | 0.411 | 0.412 | 0.412 | 0.414 | 0.417 | 0.419 |
| T cells, 48 h | 0.373 | 0.376 | 0.378 | 0.378 | 0.384 | 0.386 |

**Held-out $R^2$** 0 0.25 0.50

HCT116 has the most fitted neighbour pairs among the five cell lines. Resting T cells show the unstimulated primary-cell condition.

Models were fitted separately by screen and TSS definition. Shading in a: pointwise 95% locus-bootstrap intervals.

All three models include a distant-background intercept. Spline smoothing was tuned only on training chromosomes.

The expanded figures retain both sets of model curves for every dataset.

**Supplementary Figure 7. Models of the distance–response relationship. a**, HCT116 and resting T-cell data are shown for both TSS definitions, against expression-matched genes on other chromosomes. Lines show exponential, stretched-exponential and spline fits to individual pair contrasts through 500 kb, with total pair weight one per target and a fitted distant-background intercept. Bands are pointwise 95% locus-bootstrap intervals, conditional on the selected spline smoothing. Grey points and whiskers show empirical, target-weighted window means and their 95% intervals. All four plots use identical axes. **b**, Held-out predictive $R^2$ for every model in every screen, for both definitions; all 48 scores share a single colour scale. $R^2$ is evaluated on held-out chromosomes against a training-only intercept. Spline smoothing is tuned within the training chromosomes. Fits and scores are screen-specific, not pooled.
